# Juvenile social isolation fragments social interaction and shortens nucleus accumbens dopamine responses after regrouping in mice

**DOI:** 10.64898/2026.12.09.772628

**Authors:** Shuzheng Fang, Dominic Polsinelli, Hudson Lee, Yuzhou Hong, Masatoshi Inoue

## Abstract

1.

Early social deprivation can alter brain development and have effects on social behavior that persist even after a return to group housing. Nucleus accumbens (NAc) dopamine contributes to social interaction and is sensitive to developmental social experience. However, how juvenile social isolation (JSI) alters social-bout structure and accompanying NAc dopamine dynamics after regrouping remains unclear. Here we show that JSI fragments social interaction, alters post-onset NAc dopamine dynamics, and changes the response to dopamine transporter (DAT) inhibition. We combined bout-resolved behavioral analysis with GRAB-gDA3m fiber photometry in male C57BL/6J mice isolated from 3 to 8 weeks of age and tested 3–4 weeks after regrouping alongside group-housed controls. JSI mice spent less time interacting overall but engaged in more frequent, shorter bouts, including more self-initiated encounters. This behavioral fragmentation was accompanied by NAc dopamine responses that were less sustained after onset, despite no detectable group difference in peak amplitude. By contrast, object investigation showed no detectable housing-related differences in bout structure, dopamine peak amplitude, or decay dynamics. To test whether the social and dopamine phenotypes could be modified pharmacologically, we acutely inhibited DAT with GBR-12909. In JSI mice, this rescued the fragmented pattern of social interaction, restoring bout count to control levels and lengthening bouts. DAT inhibition also increased the integrated dopamine response in JSI mice. Together, these findings indicate that JSI reorganizes social encounters rather than simply suppressing them, and that NAc dopamine responses track this reorganization and remain sensitive to reuptake inhibition weeks after regrouping.

**Significance statement:** Early social deprivation has lasting behavioral effects, but how it reorganizes social encounters after regrouping remains unclear. Using behavioral analysis and dopamine photometry, we show that juvenile isolation fragments social interaction into more frequent, shorter encounters and reduces total interaction time weeks after regrouping. At interaction onset, nucleus accumbens dopamine peaked similarly in both groups but faded more quickly in previously isolated mice. Blocking dopamine reuptake rescued the elevated frequency and lengthened encounters in previously isolated mice. Paired comparisons also showed increased dopamine responses in these mice. These findings reveal that juvenile isolation reorganizes social engagement rather than simply suppressing it, while altering accompanying dopamine dynamics and the response to dopamine reuptake inhibition.

## 3. Introduction

Social interaction is fundamental to health and adaptive behavior across mammals (Chen and Hong, 2018; Snyder-Mackler et al., 2020), and early social experience shapes how individuals engage with others later in life. In humans, early psychosocial deprivation is associated with long-term social and mental health difficulties that can persist even after adoption into supportive families (Sonuga-Barke et al., 2017). Childhood social deprivation has also been linked to reduced ventral striatal activation in response to happy facial expressions in adolescence (Hein et al., 2020). These studies document long-term outcomes but do not resolve neuromodulator dynamics during ongoing interaction. Rodent models complement these observations by allowing experimental control over social experience and subsecond neurochemical measurements during social behavior.

In mice, changes in social behavior following postweaning isolation can persist even after a return to group housing (Makinodan et al., 2012; Bicks et al., 2020). Across rodent paradigms, however, studies report both increases and decreases in social interaction, and the persistence of these effects varies across experimental conditions (Lander et al., 2017; Walker et al., 2019; Rivera-Irizarry et al., 2020; Leventhal et al., 2026). Part of this variability may reflect how social behavior is measured. The same total interaction time can arise from a few sustained encounters or many brief contacts, without revealing which animal initiates them. Initiating and sustaining social contact may involve different processes, so early social experience could affect them differently. Bout-level analyses (Selimbeyoglu et al., 2017) and initiator-resolved scoring (Bicks et al., 2020) provide information that total interaction time alone cannot capture. Applying these analyses after regrouping can separate a change in bout frequency from a change in bout duration and identify which animal initiated each encounter. Individual bouts also provide discrete events for alignment with neural recordings.

At the circuit level, juvenile social isolation (JSI) has lasting effects on prefrontal circuits that regulate social behavior (Makinodan et al., 2012; Bicks et al., 2020; Yamamuro et al., 2020) and disrupts an infralimbic-to-nucleus accumbens (NAc) shell pathway involved in social recognition (Park et al., 2021). In this context, NAc dopamine signaling is a candidate link between early social experience and adult social behavior. Activity in the dopaminergic ventral tegmental area (VTA)-to-NAc pathway accompanies social interaction, and optogenetic activation of this pathway increases social interaction whereas inhibition decreases it (Gunaydin et al., 2014). VTA dopamine neurons encode social interaction and support social reinforcement learning (Solié et al., 2022). NAc dopamine rises during social approach and investigation and varies with partner familiarity (Dai et al., 2022). Developmental isolation also alters mesolimbic dopamine function: isolation rearing increases striatal dopamine uptake in rats (Yorgason et al., 2016), and adolescent isolation reduces NAc shell neuronal activity during social investigation and lowers D2 receptor and tyrosine hydroxylase levels (Zhang et al., 2021). Findings on dopamine release vary across developmental windows and measurement approaches (Bendersky et al., 2021; McWain et al., 2022). However, how JSI alters the time course of NAc dopamine responses during individual social encounters after regrouping remains unknown.

We therefore asked whether JSI changes social-bout structure and the NAc dopamine response weeks after regrouping. To address this, we combined bout-level behavioral analysis, GRAB-gDA3m fiber photometry (Zhuo et al., 2024), and acute dopamine transporter (DAT) inhibition with GBR-12909. We found that JSI fragmented social interaction: JSI mice spent less time interacting overall but engaged in more frequent, shorter bouts, including more self-initiated encounters. This behavioral fragmentation was accompanied by less sustained NAc dopamine responses, with no detectable difference in peak amplitude. DAT inhibition rescued the fragmented pattern of social interaction in JSI mice and produced housing-dependent changes in the integrated dopamine response.

## 4. Methods

### 4.1 Animals and housing

All animal procedures were approved by the Washington University in St. Louis Institutional Animal Care and Use Committee and conducted in accordance with institutional and Department of Comparative Medicine guidelines. Male C57BL/6J mice (RRID:IMSR_JAX:000664) were obtained from The Jackson Laboratory at weaning (3 weeks of age). Only males were studied, consistent with prior work using this paradigm (Bicks et al., 2020); the resulting limitation is addressed in the Discussion. Experiments included 48 mice across three cohorts, with 24 assigned to group housing (GH) and 24 to juvenile social isolation (JSI). Both housing conditions were represented in each cohort. Two mice died following surgery and two lost their implanted cannulas, leaving 44 mice in the primary post-regrouping dataset (GH, n = 22; JSI, n = 22).

Mice were housed in standard ventilated mouse cages in the same animal facility room. Animals were maintained on a 12 h light/dark cycle, with lights on from 11:00 PM to 11:00 AM and lights off from 11:00 AM to 11:00 PM. Food and water were available ad libitum. Cages contained standard bedding only, with no additional enrichment. Behavioral testing was performed during ZT14–ZT18 (1:00 PM to 5:00 PM), where ZT0 corresponded to lights on.

### 4.2 JSI and regrouping paradigm

The JSI and regrouping paradigm was adapted from established postweaning isolation–resocialization procedures in which mice were singly housed beginning at weaning and subsequently returned to social housing before adult behavioral testing (Makinodan et al., 2012, 2017; Bicks et al., 2020; Park et al., 2021), with modifications to the duration of isolation and the composition of the regrouped cages.

At 3 weeks of age (W3), mice from each original four-mouse cage were assigned to one of two juvenile housing conditions. Two mice were singly housed for 5 weeks (JSI), whereas the remaining two original cage mates were maintained together as a group-housed pair (GH).

At 8 weeks of age (W8), the two JSI mice were reunited with the two GH mice from their original cage, restoring the original four-mouse cage composition. Following a 2-week post-regrouping acclimation period at W9–W10, each mouse underwent the fixed-sequence object-then-social interaction assay once at W11 and once at W12, with these two sessions constituting the primary post-regrouping dataset.

### 4.3 Object and social interaction assay

Object investigation and social interaction were assessed using a fixed-sequence assay adapted from previously described reciprocal social-interaction and novel-object paradigms (Selimbeyoglu et al., 2017), with modifications to stimulus sequence and composition, stimulus duration, and social-target age. Tests were conducted in a clean, standard mouse housing cage used as the assay arena. Each 16-min session consisted of a 3-min acclimation period, a 5-min object phase with a mouse-shaped inanimate object, a second 3-min acclimation period after removal of the object, and a 5-min social phase with an unfamiliar group-housed male juvenile mouse aged 5–10 weeks. The object phase always preceded the social phase. Accordingly, object-social comparisons were interpreted as comparisons between phases of a fixed sequence rather than as a definitive test of social specificity.

Object investigation and social interaction were operationally defined as active, target-directed behavior. An object-investigation bout began when the focal mouse oriented its head toward the object or made nose contact with it. A social-interaction bout began when either mouse initiated active investigatory contact, defined by an approach with head orientation toward the other mouse or by nose contact. Body-only contact was not scored.

During the social phase, both the focal mouse and juvenile target moved freely. An object-investigation bout ended when the focal mouse withdrew from the object or ceased active investigation; a social-interaction bout ended when the mice separated or active investigation ceased.

Behavioral events were manually annotated in the RWD fiber-photometry software by an experimenter blinded to juvenile housing condition (GH or JSI) and, for pharmacology sessions, treatment. From these annotations, the analysis pipeline calculated total object-investigation or social-interaction time, bout count, individual bout duration, mouse-level mean bout duration, and bout-duration distributions.

Unless otherwise specified, social behavioral and photometry analyses included focal-initiated and mutual-initiated bouts and excluded partner-initiated bouts. Figure 3 additionally included partner-initiated bouts and analyzed each initiator category separately. Categories were defined by the animals’ movements at interaction onset. A bout was classified as focal-initiated when the focal mouse approached a stationary juvenile partner, partner-initiated when the juvenile approached a stationary focal mouse, and mutual-initiated when both animals moved toward one another within approximately ±1 s of onset. We did not classify which animal terminated each bout. Initiator-resolved bout counts therefore indicate how encounters were initiated, whereas bout duration measures how long the interaction between the two animals persisted.

### 4.4 Stereotaxic viral delivery, optical-fiber implantation, and histological verification

Viral injection and chronic fiber implantation followed procedures described previously (Selimbeyoglu et al., 2017; Inoue et al., 2019; Kishi et al., 2022). Mice underwent unilateral stereotaxic surgery at 4–5 weeks of age, during the juvenile housing-manipulation period, for expression of the fluorescent dopamine sensor GRAB-gDA3m and implantation of an optical-fiber cannula targeting the right NAc. Mice were anesthetized with isoflurane delivered through a precision vaporizer and secured in a stereotaxic frame. Perioperative analgesia consisted of subcutaneous buprenorphine base in polymer (1 mg/mL; 0.02 mL per mouse) administered before surgery.

A ready-to-use AAV1 preparation of pAAV-hSyn-GRAB-gDA3m, originally provided by Yulong Li, was obtained from Addgene (viral prep #208698-AAV1; RRID:Addgene_208698; Zhuo et al., 2024). The viral titer was 1.2 × 10¹³ genome copies/mL. A total volume of 500 nL was injected into the right NAc at the following coordinates relative to bregma: AP +1.15 mm, ML +1.65 mm, and DV −4.20 mm. Virus was infused at 100 nL/min through a 10-µL Hamilton microsyringe mounted on an RWD microsyringe pump. After infusion, the injection needle was left in place for 10 min before being slowly withdrawn to minimize viral backflow.

An optical-fiber cannula was implanted above the viral injection site at AP +1.15 mm, ML +1.65 mm, and DV −4.10 mm. The implant consisted of a 400-µm core optical fiber (NA = 0.50) housed in a 2.5-mm ceramic ferrule (RWD; Cat. No. R-FOC-F400C-50NA) and was secured to the skull using Metabond dental cement.

Following surgery, mice recovered in their assigned juvenile housing condition until regrouping at W8. Primary post-regrouping recordings began at least 6 weeks after surgery (**Section 4.2**).

After completion of the behavioral experiments, mice were deeply anesthetized with 2.5% tribromoethanol (TBE; 0.4 mL per mouse) and transcardially perfused with phosphate-buffered saline (PBS) followed by 4% paraformaldehyde (PFA). Brains were removed and post-fixed overnight in 4% PFA before sectioning at 50 µm using a vibratome.

Free-floating sections spanning the NAc injection site and optical-fiber tract were processed for anti-GFP immunofluorescence to enhance detection of GRAB-gDA3m expression. Sections were washed in PBS and incubated for 1 h at room temperature (RT) in blocking and permeabilization solution containing 5% normal donkey serum and 0.3% Triton X-100 in PBS. Sections were then incubated overnight at 4°C with a sheep anti-GFP primary antibody (Bio-Rad Laboratories, Cat. No. 4745-1051; RRID:AB_619712; 1:1,000) diluted in blocking solution. After three washes in PBS, sections were incubated for 2 h at RT with an Alexa Fluor 488-conjugated donkey anti-sheep IgG (H+L) cross-adsorbed secondary antibody (Invitrogen/Thermo Fisher Scientific, Cat. No. A-11015; RRID:AB_2534082; 1:500). Sections were subsequently counterstained with DAPI (1:10,000), mounted on glass slides using Fluoromount-G mounting medium (SouthernBiotech, Cat. No. 0100-01), and coverslipped.

Sections were imaged using confocal microscopy (Leica, Stellaris 5) with a 10× objective (NA = 0.40). Anti-GFP fluorescence was used to verify GRAB-gDA3m expression, whereas DAPI counterstaining and anatomical landmarks were used to delineate the NAc and localize the optical-fiber tract and tip relative to the sensor-expressing region. Animals were prespecified for histological exclusion if the fiber tip was located outside the intended NAc target, GRAB-gDA3m expression within the NAc was poor or absent, or tissue damage precluded reliable localization of the recording site. Histological assessment was performed and exclusion decisions were made by an investigator blinded to juvenile housing conditions. No mouse was excluded on histological grounds; other data-availability exclusions are described below.

### 4.5 Fiber photometry recording and signal processing

Fiber-photometry recordings followed previously described fiber-based fluorescence-recording approaches in freely moving mice (Selimbeyoglu et al., 2017; Kishi et al., 2022). Recordings were acquired during the object-investigation and social-interaction assay using RWD recording software version V2.0.0.37619 and processing software V2.0.0.41823.

Excitation light at 470 and 410 nm was delivered through the implanted optical fiber, and emitted fluorescence was collected through the same fiber. Optical power for the 470-nm excitation, measured at the end of the patch cord, was maintained between 10 and 20 µW. Fluorescence associated with the two excitation wavelengths was acquired simultaneously at 30.3 Hz. Behavioral video was acquired through the RWD system on the same time base as the photometry signal, and behavioral events were annotated within the RWD software, so that event markers and fluorescence shared a common clock without external synchronization. The 470-nm channel was used as the GRAB-gDA3m sensor-dependent fluorescence signal. The 410-nm channel was recorded concurrently but was not used for reference-channel regression or motion correction.

Photometry data were exported from the RWD software and analyzed offline with a custom Python pipeline written in Python 3.12.11. Analyses used NumPy 2.5.0, pandas 3.0.3, SciPy 1.18.0, Matplotlib 3.10.9, and statsmodels 0.14.5. The custom Python code used for photometry signal processing, bout-level behavioral analysis, and statistical analysis is available from the corresponding author upon request and will be made publicly available on GitHub upon acceptance of the manuscript. Slow baseline drift in the raw 470-nm signal was corrected by fitting a single-exponential trend to the complete recording, subtracting that trend, and adding back the median of the fitted trend. A linear trend was used as a fallback if the exponential fit failed. The corrected trace was then low-pass filtered at 2.5 Hz with a second-order zero-phase Butterworth filter and converted to z scores using the mean and population standard deviation of the finite samples in the complete processed recording.

Object investigation and social interaction were analyzed separately using the manually scored event markers. Behavioral and photometry analyses included only bouts within the predefined 5-min assay phase and the initiator categories specified in **Section 4.3**, with a maximum of 100 bouts per event type and recording. For photometry extraction only, social bouts shorter than 0.5 s were excluded; no minimum-duration cutoff was applied to object bouts because they were often brief. As an additional safeguard, the script imposed a 5-min cutoff relative to the first detected event of each type; this cutoff did not define the behavioral scoring interval.

For each event, a fluorescence segment extending from 6.5 s before onset to at least 2.0 s after onset was extracted. Baseline correction used the mean fluorescence from 6.5 to 0.5 s before event onset, leaving a 0.5-s interval between the end of the baseline window and onset to reduce contamination by anticipatory or onset-related activity. The primary displayed peri-event window extended from 0.5 s before onset to 2.0 s after onset. The primary dopamine-response measure was signed AUC from 0 to 2 s after interaction onset. Signed 0–2 s AUC retained positive and negative deviations and used the same window for every event, independent of bout duration. Positive-only AUC over the same 0–2 s interval was calculated as a secondary measure. Signed and positive-only AUC were also calculated across the full duration of each interaction bout; because these measures depend on both fluorescence magnitude and bout length, they were interpreted together with the corresponding behavioral duration. For the aggregate analyses, peak amplitude was measured from the smoothed mouse-level mean peri-event trace as the maximum signal between 0 and 1 s after onset relative to the event-subtracted zero baseline. The initiator-resolved analysis instead measured peak amplitude within 0–0.5 s after onset. For visualization, cumulative signed AUC was additionally plotted from 0 to 6 s after onset when sufficient data were available; these traces were descriptive and did not replace the fixed 0–2 s AUC used for primary statistical testing.

Mouse-level values were derived as follows. For behavioral summaries, bout count and total interaction time were calculated within each recording and averaged across the recordings available for each mouse, and mouse-level mean bout duration was calculated as total annotated interaction time divided by total annotated bout count across those recordings. Recordings containing annotated events of one type were retained even when no event of the other type occurred; such recordings contributed zero to the bout count and total interaction time of the absent event type. In the primary dataset, four object-phase recordings (one GH and three JSI) contained no object bouts, whereas every social-phase recording contained social bouts. Mean bout duration was undefined only when a mouse had no bouts in any contributing recording, which did not occur. For photometry outcomes, event-level measurements were first averaged within each recording, and the available recording-level means were then averaged with equal weight to obtain one value per mouse and event type, so that recordings with more detected events did not contribute more strongly to the mouse-level result. A mouse contributed to a given photometry outcome only when at least two events met the corresponding event-level inclusion criteria. In the primary dataset, 43 mice contributed two recordings (W11 and W12), and one GH mouse contributed a single recording.

Decay kinetics were measured from each mouse’s mean peri-event fluorescence trace. A copy of the trace used for peak detection, t50 and t20 measurement, and exponential fitting was smoothed with a second-order Savitzky-Golay filter. The configured 0.20-s smoothing interval corresponded to a 7-sample window at 30.3 Hz, or approximately 0.23 s. Smoothing was used only for kinetic measurements; AUC calculations and evaluation of model fit used the unsmoothed processed trace. The event-related peak was identified between 0 and 1 s after onset, and up to the first 1 s after that peak, bounded by the available trace, was fitted with a single-exponential decay model:

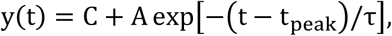

where C is the baseline offset, A is the fitted response amplitude, t_peak_ is the time of the detected peak, and τ is the exponential decay time constant. The baseline offset was fixed to zero because the event-specific pre-event baseline had already been subtracted. Fits were performed using robust nonlinear least squares with a soft-L1 loss, and τ was constrained to values between 0.05 and 5.0 s.

The direct kinetic measures t50 and t20 were calculated from the smoothed fluorescence trace independently of the exponential fit. They were defined as the first times after the peak at which the signal fell to 50% and 20%, respectively, of the peak-to-baseline amplitude. Crossing times were estimated by linear interpolation between adjacent finite samples and expressed as elapsed time after the peak; values were recorded as missing when no valid crossing occurred within the available trace.

Exponential fits were retained only when the post-peak segment contained at least eight finite samples, the fitted response amplitude was at least 0.05 z-score units, and the coefficient of determination against the unsmoothed trace was at least 0.60. Signal-to-noise ratio (SNR) was defined as the peak-to-baseline amplitude divided by pre-event noise. Pre-event noise was estimated from the −0.50 to −0.05 s interval using the scaled median absolute deviation (1.4826 × MAD), which provides a robust estimate of the standard deviation for approximately Gaussian noise; the sample standard deviation was used when this estimate could not be calculated. Fits with a calculable SNR <1.5 were rejected.

Fits were also rejected when the estimated τ approached the imposed bounds (≤0.051 or ≥4.90 s), when the decrease from the beginning of the post-peak fitting window to the minimum value in its second half was less than 10% of the fitted response amplitude, or when more than 60% of consecutive sample-to-sample changes in the smoothed post-peak fitting segment were nondecreasing. Additional quality control was applied to identify fluorescence responses that were not adequately described by a single-exponential decay. The smoothed trace was examined beginning 0.20 s after the primary peak and continuing for up to 2 s after the peak, bounded by the available peri-event trace. A secondary peak caused rejection when its height above baseline and its prominence were at least 40% of the primary peak-to-baseline amplitude. Candidate secondary peaks were required to be separated by at least 0.15 s. Post-peak rebound was also assessed from the fraction of consecutive samples that increased by more than 1% of the primary peak-to-baseline amplitude. The fitted τ value was rejected when this rising fraction exceeded 60%. Kinetic quality-control decisions were automated; no decay value was removed by visual inspection. Failed fits set τ to missing without excluding otherwise valid behavioral or photometry outcomes, including directly measured t50 and t20. Social decay measures are shown in Figures S1 and S3. All mice had valid fitted τ values in the primary social analysis (22 GH and 22 JSI). In the first-session pharmacology analysis, GH vehicle and GH GBR each retained 10 of 11 mice, JSI vehicle retained 9 of 10, and JSI GBR retained 11 of 12. Three τ fits failed the R² criterion and one was rejected for a secondary post-peak response. Peri-event waveforms were excluded if their length did not match the configured time vector, if more than 20% of samples were nonfinite, or if fewer than 80% of samples in the configured waveform QC window were finite. Signed AUC, positive-only AUC, peak amplitude, and response direction were not used to exclude individual events. Low-signal event screening was disabled.

### 4.6 GBR-12909 pharmacology

GBR-12909 dihydrochloride, a DAT inhibitor, was obtained from Calbiochem/MilliporeSigma (catalog no. 505732). It was dissolved in PBS at 1 mg/mL and administered intraperitoneally at 10 mg/kg in a volume of 10 mL/kg. The dose and route are consistent with previous mouse studies (Mcgeehan et al., 2004; Xu et al., 2009). Vehicle-treated mice received PBS at the same weight-adjusted volume. Behavioral testing and fiber photometry began 30–40 min after injection. Pharmacological testing was performed after completion of the W11–W12 primary recordings.

The pharmacology experiment was conducted across three independent cohorts. During the first treatment session, mice were randomly assigned within each cohort and juvenile housing condition to receive GBR-12909 or PBS, with approximately equal numbers assigned to each treatment. One week later, mice in cohorts 2 and 3 received the opposite treatment, so that treatment order was counterbalanced within those cohorts. Cohort 1 received only the first treatment session. Animal loss and recording failures after that session left too few mice to repeat it within the age window used for pharmacological testing. The primary pharmacology analysis therefore used only the first treatment session from all three cohorts. The second treatment session was used only for within-mouse PBS-versus-GBR comparisons among animals with complete measurements under both conditions. Injections were prepared and administered by an experimenter not involved in behavioral scoring.

Sample sizes varied by outcome according to data availability and quality control and are reported in the corresponding figure panels. The paired social mean-bout-duration and signed 0–2 s AUC datasets each contained 15 GH and 15 JSI mice with complete measurements under both treatments. Paired social τ analyses included 14 mice per housing group after kinetic-fit quality control.

During each treatment session, mice underwent the assay and photometry procedures described in Sections 4.3–4.5. Behavioral outcomes were those defined in **Section 4.3**, with bout frequency also calculated. Mean velocity during the 5-min object-investigation trial was calculated using EthoVision XT 18 (Noldus). One trial-level mean velocity per mouse was used in six exploratory, unadjusted two-sided Welch independent-samples t tests (GH vehicle, n = 11; JSI vehicle, n = 10; GH GBR, n = 11; JSI GBR, n = 12; Fig. S2*D*). These velocity comparisons were not included in the photometry comparison families.

### 4.7 Additional behavioral control assays

Open-field and tail-suspension tests were used to assess locomotion, anxiety-related avoidance, and stress-coping behavior. These assays were run at W16 to W17, after completion of the pharmacology experiment. The open-field test was conducted first, followed approximately 1 week later by the tail-suspension test. No drug was administered during either assay, and mice were not connected to the photometry patch cord. Lost videos or corrupted recording files reduced the available sample sizes for these assays. Open-field analyses included 21 GH and 21 JSI mice, and tail-suspension analyses included 19 GH and 21 JSI mice. Analyses used available recordings without imputation; the lower sample sizes did not result from statistical outlier exclusion. Experimenters were blinded to housing conditions during testing and analysis.

#### Open-field test

Mice were placed individually in the center of a square arena (50 × 50 cm; wall height, 30 cm) and allowed to explore freely for 10 min under illumination of approximately 350 lux at the center of the arena. Mice were not habituated to the arena before testing, allowing exploration of a novel environment to be assessed. Behavior was recorded and analyzed using EthoVision XT 18 (Noldus, RRID:SCR_000441) tracking software. The center point of the animal was used to determine zone occupancy. The border zone was defined as the approximately 8-cm-wide region extending inward from each wall, leaving a central region measuring approximately 34 × 34 cm. Outcome measures included time spent in the center and border zones, total distance traveled, and mean velocity (cm/s). The arena was cleaned with 70% ethanol between animals.

#### Tail-suspension test

The tail-suspension test (Steru et al., 1985) was performed with force-based quantification of movement adapted from a previously described approach (Seo et al., 2019), with modifications to the recording hardware and offline classification algorithm. Mice were suspended by adhesive tape applied 1 cm from the tip of the tail, approximately 30 cm above the base of a custom apparatus built around a 1-kg load cell read by an HX711 24-bit analog-to-digital converter. Mice were out of reach of any surface, and testing was conducted in darkness.

Each session comprised a 2-min habituation period followed by a 4-min measurement period; only the measurement period was analyzed. Force was sampled at 10.4 Hz and analyzed offline with a custom Python script. Each recording was baseline-corrected by subtracting the median force during the first 10 s of the measurement period. Movement was quantified using the sample standard deviation of baseline-corrected force within a centered rolling window of approximately 1 s. An adaptive movement threshold was calculated separately for each recording from the lower half of the movement-score distribution. The threshold was set to the median of this subset plus four times its robust standard-deviation estimate (1.4826 × median absolute deviation), with a minimum threshold of 0.15 in the native force-signal units. Samples exceeding the threshold were classified as moving; remaining samples were classified as immobile. Moving bouts shorter than approximately 0.5 s were first reassigned as immobile, followed by reassignment of immobile bouts shorter than approximately 0.5 s as moving. Total moving and immobile times were calculated by summing the timestamp intervals assigned to each state, and percentages were calculated relative to the analyzed recording duration. Automated classifications and force traces in the available recordings were visually inspected for classification or recording errors; none was found. No mouse met the prespecified exclusion criterion of falling from the tape.

### 4.8 Experimental design and statistical analysis

The study compared two juvenile housing conditions, GH and JSI, in male mice as a between-subject factor. The pharmacology experiment additionally included treatment (PBS or GBR-12909) as a between-subject factor in the primary first-session analysis and as a within-subject factor in the secondary paired analysis. Mice were studied in three cohorts, each containing both housing conditions; cohort was not included as a factor in the primary statistical models. Randomization, blinding, data-availability criteria, and outcome-specific exclusion procedures are described in the preceding Methods sections.

No formal a priori power calculation was performed. Sample size was determined pragmatically by the planned cohort structure and experimental feasibility rather than a prespecified effect-size estimate.

The mouse served as the experimental unit for all inferential analyses; mouse-level summaries were calculated as described in **Section 4.5**. GH–JSI comparisons used two-sided Welch’s t tests. Distributions of mouse-level mean bout duration were additionally compared with two-sided Kolmogorov–Smirnov and Mann–Whitney U tests; these secondary distributional comparisons were not adjusted for multiplicity. Peak amplitude and decay measures complemented the primary signed 0–2 s AUC outcome by characterizing response shape and kinetics. For fixed-sequence object–social comparisons, object- and social-phase mouse-level values were compared within each housing group using two-sided paired t tests. To test whether the phase difference depended on housing history, a within-mouse difference score (social minus object) was calculated for each outcome and compared between GH and JSI mice using a two-sided Welch’s t test. This comparison tested the difference in phase effects between housing groups and was reported as the Housing × Stimulus interaction. P values were reported without adjustment for multiple comparisons. Because the object phase always preceded the social phase, these analyses quantify differences between phases of the fixed sequence rather than isolating an effect of stimulus identity.

For the first-session pharmacology dataset, housing history (GH or JSI), treatment (PBS or GBR-12909), and their interaction were tested with two-factor ordinary least-squares models using sum contrasts and HC3 heteroscedasticity-robust covariance estimates. The interaction term is reported throughout as the Housing × Treatment interaction. Each main effect and the interaction were evaluated with a one-degree-of-freedom robust Wald F test. Pairwise group comparisons used two-sided Welch’s t tests on mouse-level values. For each event type and outcome metric, Holm adjustment was applied separately to two families of comparisons: housing differences under vehicle and GBR-12909, and treatment differences within GH and JSI mice. Each family comprised two comparisons.

Secondary crossover comparisons used two-sided paired t tests on PBS and GBR-12909 values matched within mouse and housing group. Holm adjustment was applied across the two within-housing treatment comparisons (PBS versus GBR-12909 in GH and JSI mice) for each outcome. Housing dependence of the drug effect was tested by comparing within-mouse change scores (GBR − PBS) between GH and JSI mice with a two-sided Welch’s t test. Because the crossover was incomplete, period and carryover effects were not modeled. These paired tests used only complete retained pairs and were analyzed separately from the first-session comparison families. Figure 3 initiator-resolved comparisons were performed separately for focal-initiated, partner-initiated, and mutual-initiated bouts. Holm adjustment was applied across the three GH–JSI comparisons within each outcome; these separate comparisons were not treated as a test of a Housing × Initiator-class interaction.

Secondary paired analyses and initiator-resolved comparisons were interpreted as exploratory, with adjusted p values reported where applicable. Mice with no bouts in a given class contributed zero to bout-count analyses and were treated as missing for bout-duration and photometry outcomes in that class.

No mouse or matched pair was excluded because of extreme behavioral or photometry outcome values. Data-availability and event-level quality criteria remained applicable as described in the preceding Methods sections.

Unless otherwise noted, data are presented as mean ± SEM with individual mice shown. Outcome-specific sample sizes and p values are reported in the Results and figure legends. Detailed statistical results are provided in Table S1. The behavioral and photometry datasets supporting the findings of this study will be made publicly available on GitHub upon acceptance and are available from the corresponding author on request. All main and supplementary figure annotations display raw (unadjusted) p values, including paired comparisons and interaction labels. Holm-adjusted pairwise values are reported in the text and legends and used for inference wherever a correction family is specified. All t tests were two-sided, with significance defined as p < 0.05 using adjusted values where applicable. Software versions are given in **Section 4.5**; analyses also used custom NumPy-based calculations.

## 5. Results

### 5.1 JSI reduces cumulative social interaction and fragments bout structure

To determine whether JSI alters the amount and temporal organization of social interaction after regrouping, we quantified total interaction time, bout count, and mean bout duration. Male mice were weaned at 3 weeks of age (W3) and housed either singly (JSI) or with cage mates (GH) for 5 weeks, then regrouped at 8 weeks of age (W8) into their original cages (Fig. 1*A*). After a 2-week acclimation period, each mouse underwent the fixed-sequence object-then-social interaction assay once per week at 11 and 12 weeks of age (W11 and W12).

**Figure 1.**
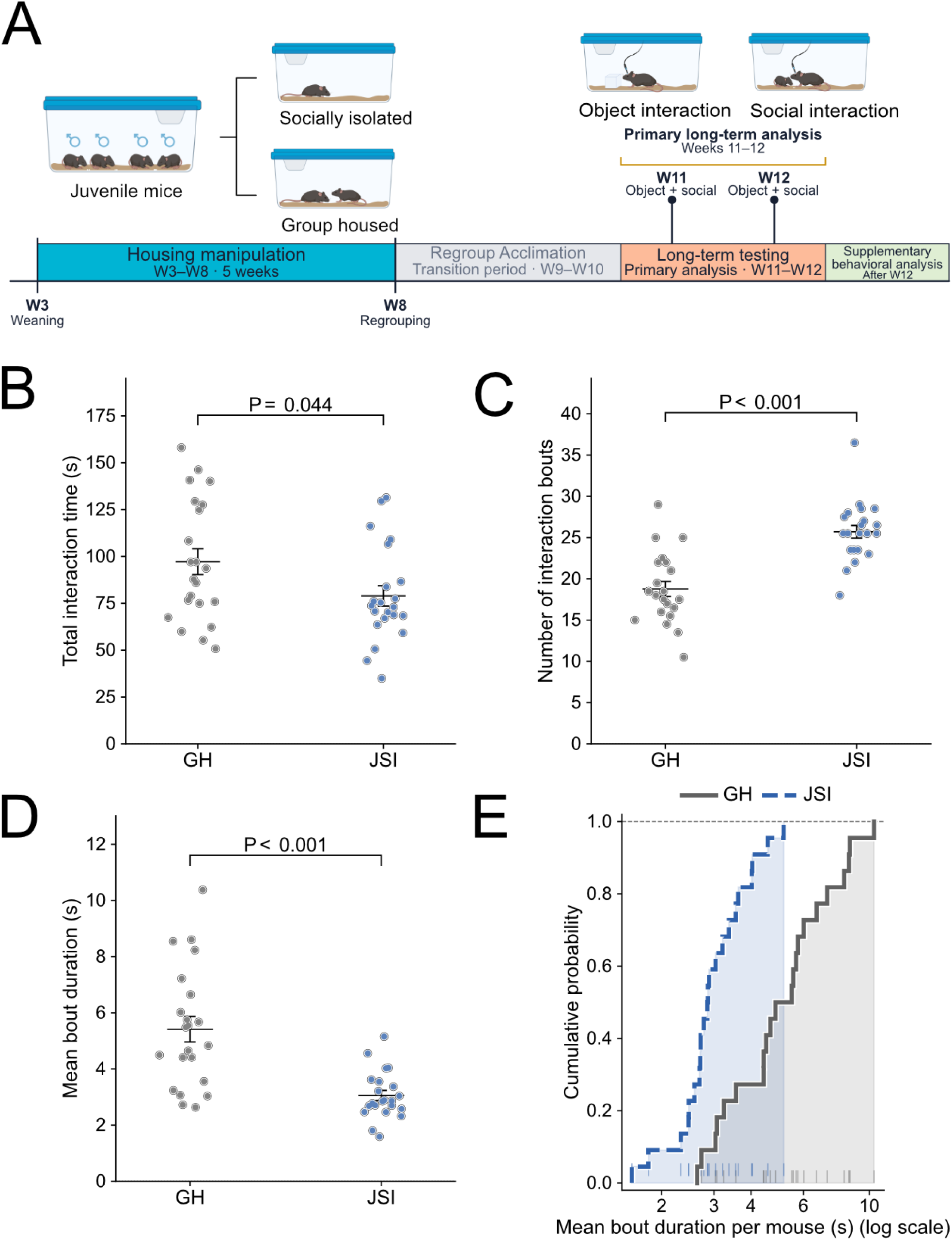
JSI reduces cumulative social interaction and fragments social-bout structure after regrouping. ***A***, Experimental timeline. Male mice were weaned at W3, assigned to GH or JSI for 5 weeks, and regrouped at W8. W9–W10 comprised the regrouping acclimation period. The primary analysis shown here uses the object and social recordings at W11–W12; supplementary behavioral testing occurred after W12. ***B***, Mean total social-interaction time per 5-min social recording (GH, n = 22; JSI, n = 22; p = 0.044). ***C***, Mean number of social-interaction bouts per 5-min social recording (GH, n = 22; JSI, n = 22; p < 0.001). ***D***, Mouse-level mean social-bout duration calculated from the total interaction time divided by the bout count across available long-term recordings for each mouse (GH, n = 22; JSI, n = 22; p < 0.001). ***E***, Empirical cumulative distributions of mouse-level mean social-bout duration (GH, n = 22; JSI, n = 22). The JSI distribution was shifted toward shorter durations (Kolmogorov–Smirnov D = 0.636, p = 0.000168). A supplementary two-sided Mann–Whitney U test also supported a between-group difference (p = 3.80 × 10⁻⁵). The x axis is shown on a logarithmic scale for visualization; all statistical tests used the underlying mouse-level values. In ***B*–*D***, points represent mice, horizontal lines show group means, and error bars show SEM. Comparisons in ***B*–*D*** used two-sided Welch’s t tests. All displayed p values are raw (unadjusted).

We first analyzed social bouts in which the GH or JSI mouse approached a stationary juvenile partner (focal-initiated) or both mice approached one another around bout onset (mutual-initiated). Across these bouts, JSI mice spent less time interacting with the juvenile partner than GH controls (GH, 97.2 ± 6.9 s; JSI, 79.0 ± 5.4 s per 5-min recording; mean ± SEM; n = 22 per group; t(39.8) = 2.08, p = 0.044; Fig. 1*B*). The reduction in total interaction time did not reflect fewer contacts. JSI mice made more social-interaction bouts (GH, 18.8 ± 0.9; JSI, 25.7 ± 0.8; t(40.9) = −5.81, p < 0.001; Fig. 1*C*), but each bout was shorter on average (GH, 5.42 ± 0.46 s; JSI, 3.06 ± 0.18 s; t(27.6) = 4.79, p < 0.001; Fig. 1*D*). The distribution of mouse-level mean bout duration was also shifted toward shorter interactions after isolation (Kolmogorov-Smirnov D = 0.636, p < 0.001; Fig. 1*E*). Thus, JSI reduced cumulative social interaction while redistributing social behavior into more frequent, shorter bouts.

### 5.2 JSI shortens the NAc dopamine response without a detectable change in peak amplitude

Because NAc dopamine is recruited during social investigation (Gunaydin et al., 2014; Dai et al., 2022), we asked whether the shorter social encounters after JSI were accompanied by changes in dopamine-response magnitude or time course. Peak amplitude does not capture response persistence, so we quantified signed area under the curve (AUC) over the first 2 seconds after interaction onset and initial post-peak decay alongside peak amplitude.

To address this question, GRAB-gDA3m was expressed in the NAc, and fluorescence was recorded through an implanted optical fiber while mice investigated the juvenile social target. Post hoc histology confirmed GRAB-gDA3m expression and fiber placement in the NAc (Fig. 2*A,B*). Social-interaction onset elicited a rapid dopamine response in both groups (Fig. 2*C*). Peak amplitude did not differ significantly between GH and JSI mice (GH, 1.66 ± 0.15 z-score units; JSI, 1.45 ± 0.11; mean ± SEM; n = 22 per group; t(38.5) = 1.21, p = 0.235; Fig. 2*D*). In contrast, signed AUC over the first 2 s after onset was lower in JSI mice (GH, 0.71 ± 0.06 z-score·s; JSI, 0.45 ± 0.07 z-score·s; t(40.9) = 2.87, p = 0.007; Fig. 2*E*). Because AUC was calculated over the same fixed window for every event, the difference was not a direct arithmetic consequence of integrating over shorter behavioral bouts. Fitted τ and directly measured t50 after peak were also shorter in JSI mice (τ: GH, 0.39 ± 0.06 s; JSI, 0.24 ± 0.02 s; t(26.6) = 2.19, p = 0.037; t50: GH, 0.29 ± 0.04 s; JSI, 0.20 ± 0.01 s; t(25.8) = 2.40, p = 0.024), whereas t20 after peak did not differ detectably between groups (GH, 0.47 ± 0.04 s, n = 19; JSI, 0.41 ± 0.04 s, n = 22; t(39.0) = 0.89, p = 0.377; Fig. S1*A–C*). The cumulative AUC traces showed progressively less post-onset signal accumulation in JSI mice over the extended analysis window (Fig. 2*F*). Together, these results indicate that JSI shortened the NAc dopamine response: the integrated response was reduced and the initial post-peak decay was faster, without a detectable change in peak amplitude.

**Figure 2.**
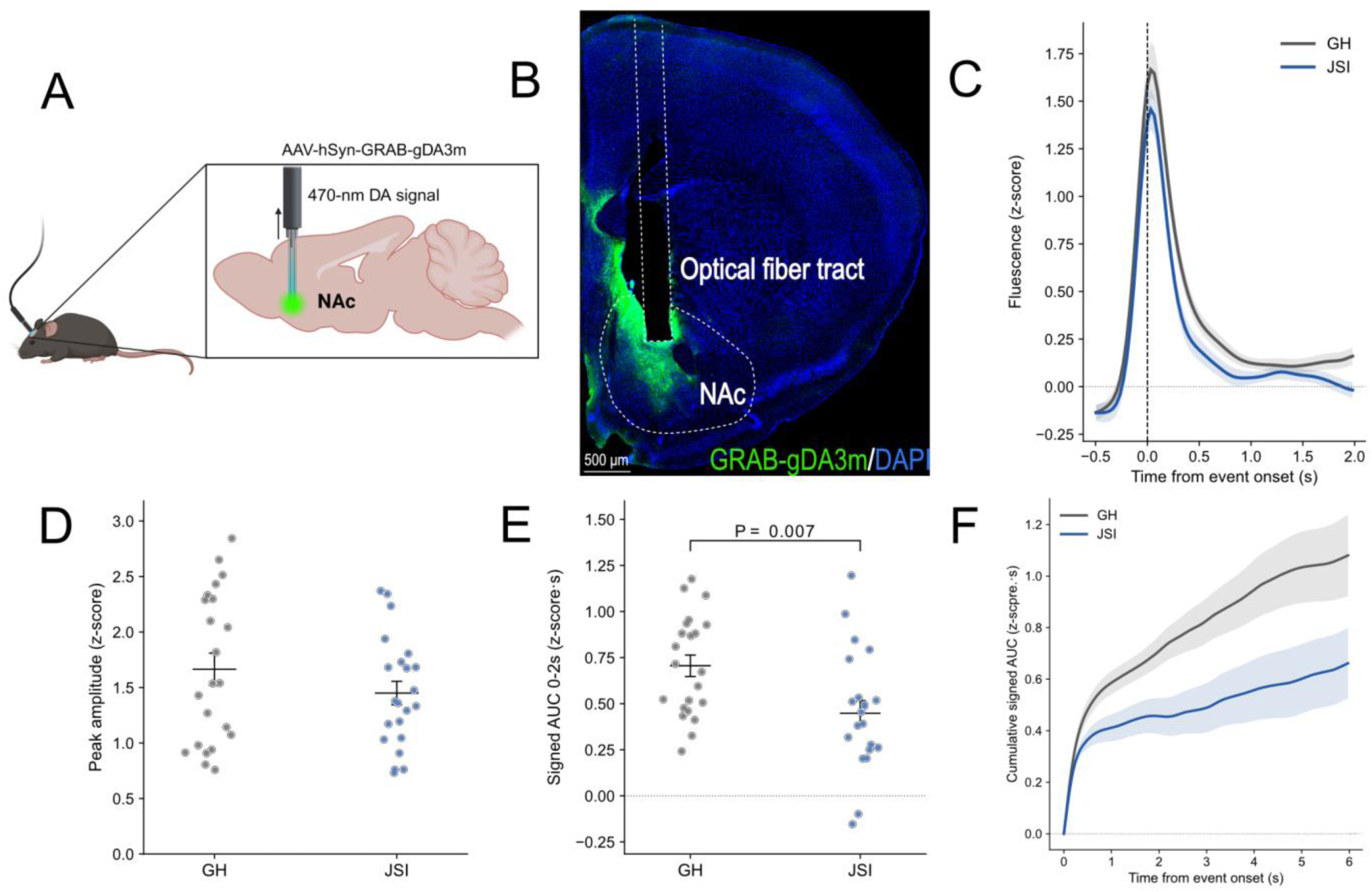
JSI shortens the NAc dopamine response during social interaction. ***A***, Fiber-photometry approach. AAV-hSyn-GRAB-gDA3m was expressed in the NAc, and fluorescence was recorded through an implanted optical fiber. ***B***, Representative section showing GRAB-gDA3m expression, DAPI, the NAc boundary, and the optical-fiber tract; scale bar, 500 µm. ***C***, NAc dopamine responses aligned to social-interaction onset (GH, n = 22; JSI, n = 22). Lines show group means, shaded bands show SEM, and the dashed line marks event onset. ***D***, Mouse-level peak amplitude of the social-interaction-evoked response (GH, n = 22; JSI, n = 22; p = 0.235). ***E***, Mouse-level signed dopamine AUC from 0 to 2 s after social-interaction onset (GH, n = 22; JSI, n = 22; p = 0.007). ***F***, Cumulative signed AUC from 0 to 6 s after social-interaction onset (GH, n = 22; JSI, n = 22). Lines show group means and shaded bands show SEM. In **D** and **E**, points represent mice, horizontal lines show group means, and error bars show SEM. Comparisons in D and E used two-sided Welch’s t tests. All displayed p values are raw (unadjusted).

### 5.3 Initiator-resolved scoring identifies an increase in focal-initiated bout count after JSI

The increase in overall bout count raised a further question: which animal initiated the additional encounters? We next examined social bouts by initiator class to distinguish focal-initiated encounters from mutual-initiated encounters and assess partner-initiated encounters, which were excluded from Figures 1 and 2 (Fig. 3*A*). JSI mice made more focal-initiated bouts than GH mice (GH, 14.8 ± 0.9; JSI, 20.8 ± 1.0 bouts per 5 min; mean ± SEM; n = 22 per group; t(41.6) = −4.42; raw and Holm-adjusted p < 0.001), whereas no detectable housing-related differences were observed in partner-initiated (GH, 3.1 ± 0.4; JSI, 3.4 ± 0.4; t(41.8) = −0.53; Holm-adjusted p = 0.601) or mutual-initiated (GH, 4.0 ± 0.4; JSI, 4.9 ± 0.5; t(38.2) = −1.40; Holm-adjusted p = 0.341) bout counts (Fig. 3*B*).

**Figure 3.**
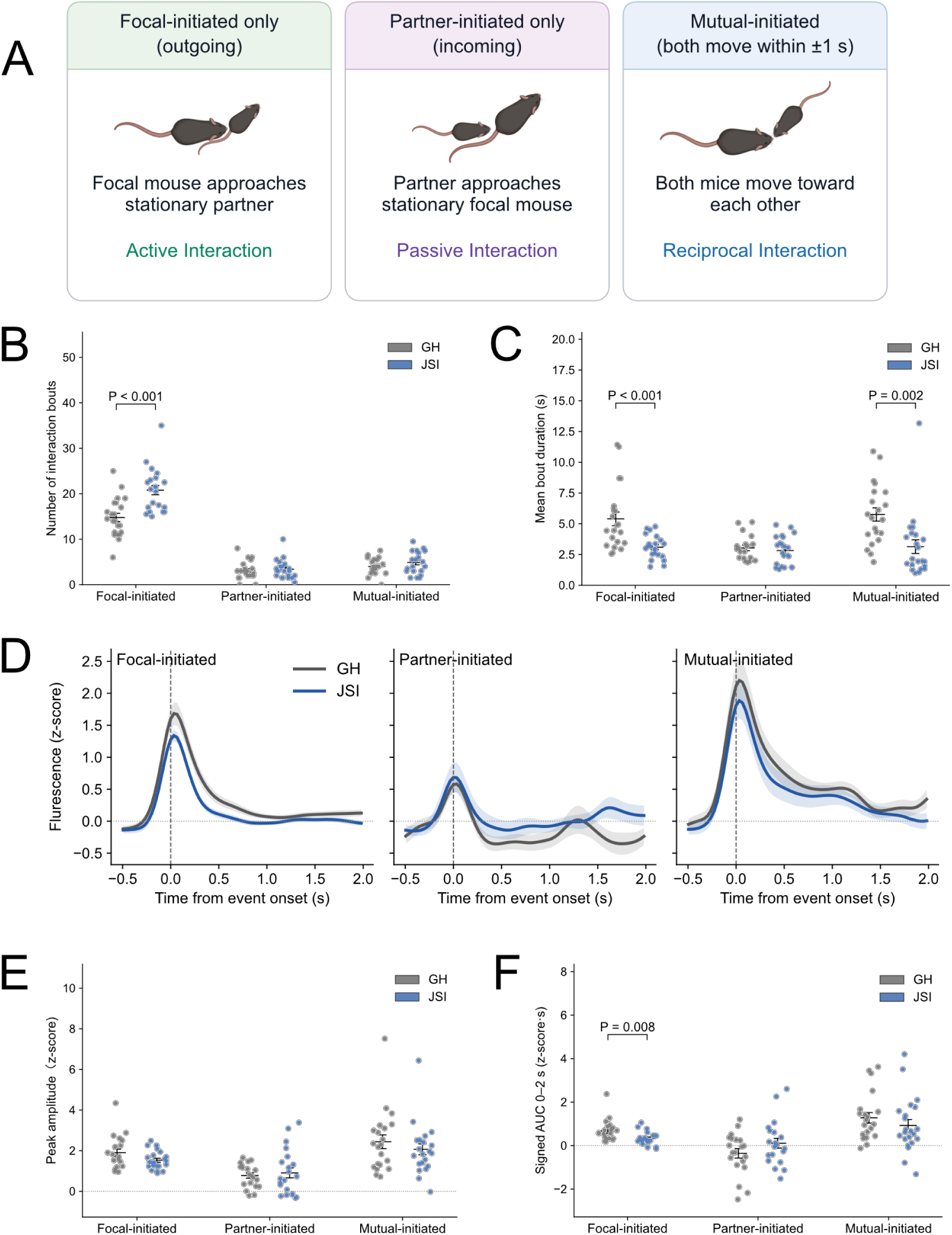
Initiator-resolved social-interaction microstructure after JSI. ***A***, Initiator-class definitions. This analysis included partner-initiated bouts in addition to the focal-initiated and mutual-initiated bouts included in Figures 1 and 2. Focal-initiated: the focal mouse approaches a stationary partner. Partner-initiated: the partner approaches a stationary focal mouse. Mutual-initiated: both mice move toward each other within approximately ±1 s; these bouts were not merged into the focal-initiated category. Bout onset required head orientation toward or nose contact with the partner; body-only contact was not scored. ***B***, Mean bout count per 5-min social recording by initiator class, averaged across available recordings for each mouse. Focal-initiated: GH, n = 22; JSI, n = 22; raw p < 0.001; Holm-adjusted p < 0.001. Partner-initiated: GH, n = 22; JSI, n = 22; raw p = 0.601; Holm-adjusted p = 0.601. Mutual-initiated: GH, n = 22; JSI, n = 22; raw p = 0.170; Holm-adjusted p = 0.341. Recordings with no bouts in a class contributed zero to that class’s bout count. **C**, Mouse-level mean bout duration by initiator class. Focal-initiated: GH, n = 22; JSI, n = 22; raw p < 0.001; Holm-adjusted p = 0.002. Partner-initiated: GH, n = 20; JSI, n = 22; raw p = 0.528; Holm-adjusted p = 0.528. Mutual-initiated: GH, n = 21; JSI, n = 22; raw p = 0.002; Holm-adjusted p = 0.003. Because termination identity was not scored, duration reflects persistence of the dyadic interaction rather than which mouse ended the bout. In B, C, E, and F, horizontal lines show group means, error bars show SEM, and points represent mice. ***D***, NAc dopamine responses aligned to social-interaction onset separated by initiator class. Focal-initiated: GH, n = 22; JSI, n = 22. Partner-initiated: GH, n = 20; JSI, n = 21. Mutual-initiated: GH, n = 21; JSI, n = 22. Lines show means and shaded bands show SEM. ***E***, Mouse-level peak amplitude within 0–0.5 s after social-interaction onset by initiator class. Focal-initiated: GH, n = 22; JSI, n = 22; raw p = 0.068; Holm-adjusted p = 0.205. Partner-initiated: GH, n = 20; JSI, n = 21; raw p = 0.647; Holm-adjusted p = 0.781. Mutual-initiated: GH, n = 21; JSI, n = 22; raw p = 0.391; Holm-adjusted p = 0.781. ***F***, Mouse-level signed 0–2 s AUC by initiator class. Focal-initiated: GH, n = 22; JSI, n = 22; raw p = 0.008; Holm-adjusted p = 0.023. Partner-initiated: GH, n = 20; JSI, n = 21; raw p = 0.143; Holm-adjusted p = 0.286. Mutual-initiated: GH, n = 21; JSI, n = 22; raw p = 0.338; Holm-adjusted p = 0.338. GH–JSI comparisons used two-sided Welch’s t tests with Holm correction across the three initiator classes (Methods). Brackets show unadjusted p values; Holm-adjusted values are reported above.

We also compared bout duration within each initiator class. Focal-initiated bouts were shorter in JSI than GH mice (GH, 5.40 ± 0.55 s; JSI, 3.09 ± 0.20 s; n = 22 per group; t(26.4) = 3.94; Holm-adjusted p = 0.002). Mutual-initiated bouts were also shorter in JSI mice (GH, 5.75 ± 0.54 s; JSI, 3.14 ± 0.56 s; GH, n = 21; JSI, n = 22; t(41.0) = 3.36; Holm-adjusted p = 0.003). Partner-initiated bout duration showed no detectable housing-related difference (GH, 3.04 ± 0.22 s; JSI, 2.82 ± 0.25 s; GH, n = 20; JSI, n = 22; t(39.9) = 0.64; Holm-adjusted p = 0.528; Fig. 3*C*).

We next stratified the social-interaction-evoked NAc dopamine response by initiator class (Fig. 3*D*). Onset-aligned traces showed prominent early dopamine responses during focal-initiated and mutual-initiated bouts in both housing groups, whereas partner-initiated bouts showed smaller mean responses. Peak amplitude showed no detectable GH–JSI difference within focal-initiated, partner-initiated, or mutual-initiated bouts (all Holm-adjusted p ≥ 0.205; Fig. 3*E*). Signed 0–2 s AUC was lower in JSI than GH mice during focal-initiated bouts (GH, 0.67 ± 0.10 z-score·s; JSI, 0.33 ± 0.06 z-score·s; t(35.0) = 2.83; raw p = 0.008; Holm-adjusted p = 0.023; Fig. 3*F*). The direction of this difference was consistent with the aggregate AUC reduction shown in Figure 2*E*. No housing-related AUC difference was detected during partner-initiated or mutual-initiated bouts (Holm-adjusted p = 0.286 and p = 0.338, respectively). Thus, these analyses indicate that JSI mice initiated more encounters, but that these encounters were shorter and accompanied by smaller integrated NAc dopamine responses; mutual-initiated encounters were also shorter.

### 5.4 JSI does not detectably alter behavior or dopamine responses during object investigation

We used object investigation as a nonsocial comparison within the same assay (Fig. 4*A*). GH and JSI mice did not differ detectably in total object-investigation time (GH, 15.2 ± 3.6 s; JSI, 13.9 ± 1.7 s per 5-min recording; mean ± SEM; t(29.8) = 0.32, p = 0.749), object-bout count (GH, 12.1 ± 1.2; JSI, 12.7 ± 1.3; t(41.7) = −0.35, p = 0.726), or mean object-bout duration (GH, 1.15 ± 0.15 s; JSI, 1.08 ± 0.06 s; t(28.5) = 0.46, p = 0.650; n = 22 per group; Fig. 4*B*). Thus, the object-phase analysis did not show the behavioral fragmentation observed during social interaction (Fig. 1*B–D*). Object-investigation onset elicited a NAc dopamine response in both groups (Fig. 4*C*); neither peak amplitude (GH, 0.96 ± 0.24; JSI, 0.67 ± 0.07 z-score units; t(25.2) = 1.18, p = 0.248) nor signed 0–2 s AUC (GH, 0.09 ± 0.12 z-score·s; JSI, −0.04 ± 0.09 z-score·s; t(38.6) = 0.92, p = 0.363; Fig. 4*D*) differed detectably between GH and JSI mice. Within each housing group, the later social phase produced a larger dopamine peak (GH, p = 0.007; JSI, p < 0.001; Fig. 4*E*) and greater signed 0–2 s AUC (GH, t(21) = 4.97; JSI, t(21) = 4.86; both p < 0.001; Fig. 4*F*) than the object phase. The size of the object-to-social change did not differ detectably between groups (Housing × Stimulus interaction: peak, p = 0.784; AUC, p = 0.443). These results distinguish the social-phase phenotype from the object-phase outcomes, although the fixed assay sequence prevents attribution of phase differences uniquely to stimulus identity.

**Figure 4.**
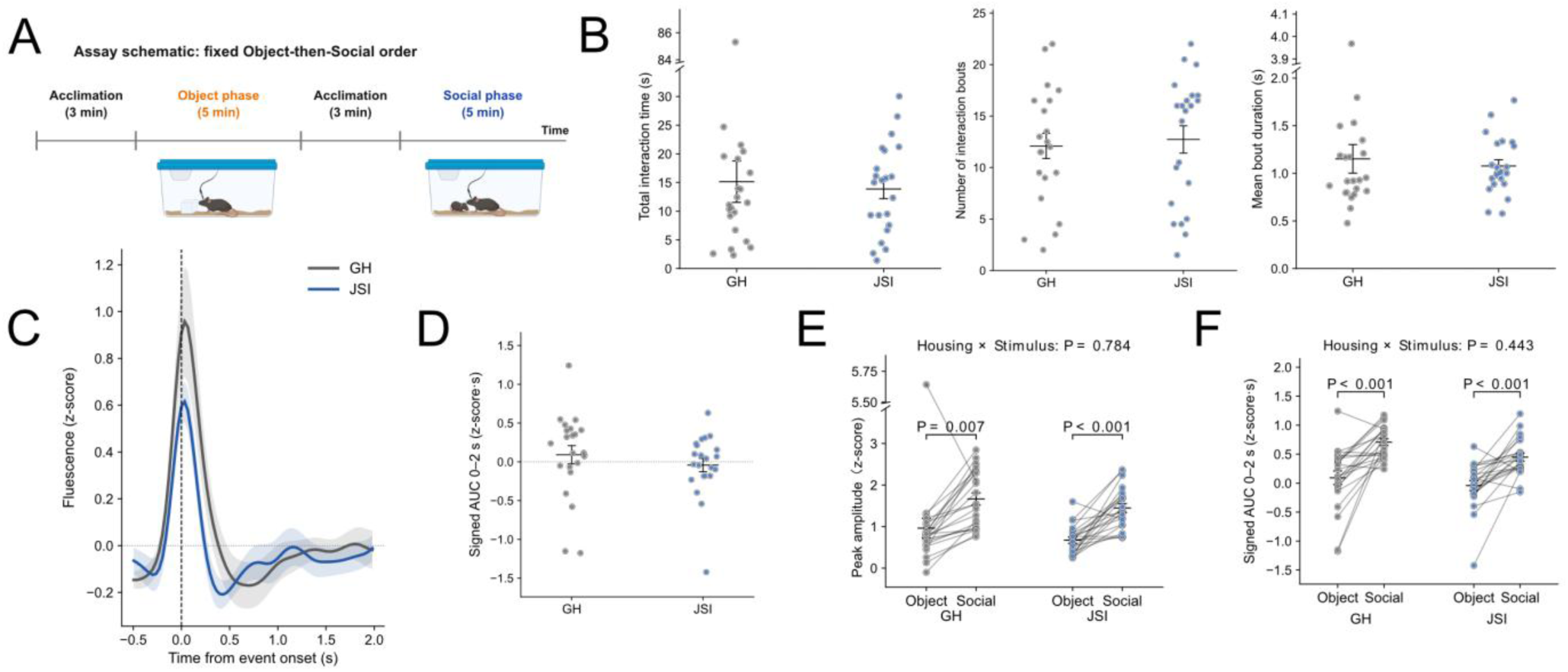
Object investigation and accompanying NAc dopamine responses do not differ detectably between housing groups. ***A***, Fixed-sequence assay schematic: 3-min acclimation, 5-min object phase, 3-min acclimation, and 5-min social phase. ***B***, Object-phase behavioral summaries, left to right: total interaction time per 5-min object recording (p = 0.749), number of object-investigation bouts per recording (p = 0.726), and mouse-level mean object-bout duration (p = 0.650); GH, n = 22; JSI, n = 22; two-sided Welch’s t tests. Values were averaged across available recordings (Methods). Broken y axes in the first and third plots omit empty intervals. ***C***, NAc dopamine responses aligned to object-investigation onset in z-score units (GH, n = 22; JSI, n = 22). Lines show group means, shaded bands show SEM, and the dashed line marks event onset. ***D***, Mouse-level signed 0–2 s AUC after object-investigation onset (GH, n = 22; JSI, n = 22; p = 0.363). ***E***, Paired within-mouse object-versus-social peak amplitude: GH, p = 0.007; JSI, p < 0.001 (n = 22 per group). Housing × Stimulus p = 0.784. A broken y axis omits an empty interval. ***F***, Paired within-mouse object-versus-social signed 0–2 s AUC: GH, p < 0.001; JSI, p < 0.001 (n = 22 per group; two-sided paired t tests). The Housing × Stimulus interaction, p = 0.443. In **B** and **D–F**, points represent mice, horizontal lines show group means, and error bars show SEM; lines in **E** and **F** connect values from the same mouse. Comparisons used two-sided Welch’s t tests in ***B*** and ***D*** and two-sided paired t tests in ***E*** and ***F***; Housing × Stimulus interactions were tested as described in Methods. All displayed p values are raw (unadjusted).

### 5.5 DAT inhibition reorganizes social-bout structure in JSI mice

The shorter social bouts and reduced integrated dopamine response after JSI prompted us to ask whether altering dopamine reuptake could modify this phenotype. DAT-mediated uptake shapes extracellular dopamine dynamics, and isolation-reared rats show increased striatal dopamine uptake (Yorgason et al., 2016). We therefore tested whether acute DAT inhibition with GBR-12909 altered social-bout structure and the accompanying NAc dopamine responses after regrouping.

Following the W11–W12 recordings, mice received GBR-12909 or PBS vehicle before the interaction assay (Fig. 5*A*). The primary pharmacology analysis used the first treatment session from all three cohorts, whereas secondary paired analyses compared treatments within mice from cohorts 2 and 3 that completed both conditions. In the primary first-session analysis, total social-interaction time did not show a significant Housing × Treatment interaction (F(1, 40) = 1.10, p = 0.301; Fig. 5*B*), whereas bout count did (F(1, 40) = 9.37, p = 0.0039; Fig. 5*C*). Bout counts (mean ± SEM, bouts per 5 min) were 17.8 ± 1.1 in GH vehicle, 25.9 ± 0.9 in JSI vehicle, 20.0 ± 2.0 in GH GBR, and 18.7 ± 1.6 bouts in JSI GBR mice. Vehicle-treated JSI mice had more bouts than vehicle-treated GH mice (raw and Holm-adjusted p < 0.001), and GBR-12909 reduced bout count in JSI mice relative to JSI vehicle (raw p = 0.001; Holm-adjusted p = 0.003), but did not detectably change it in GH mice (raw and Holm-adjusted p = 0.344).

**Figure 5.**
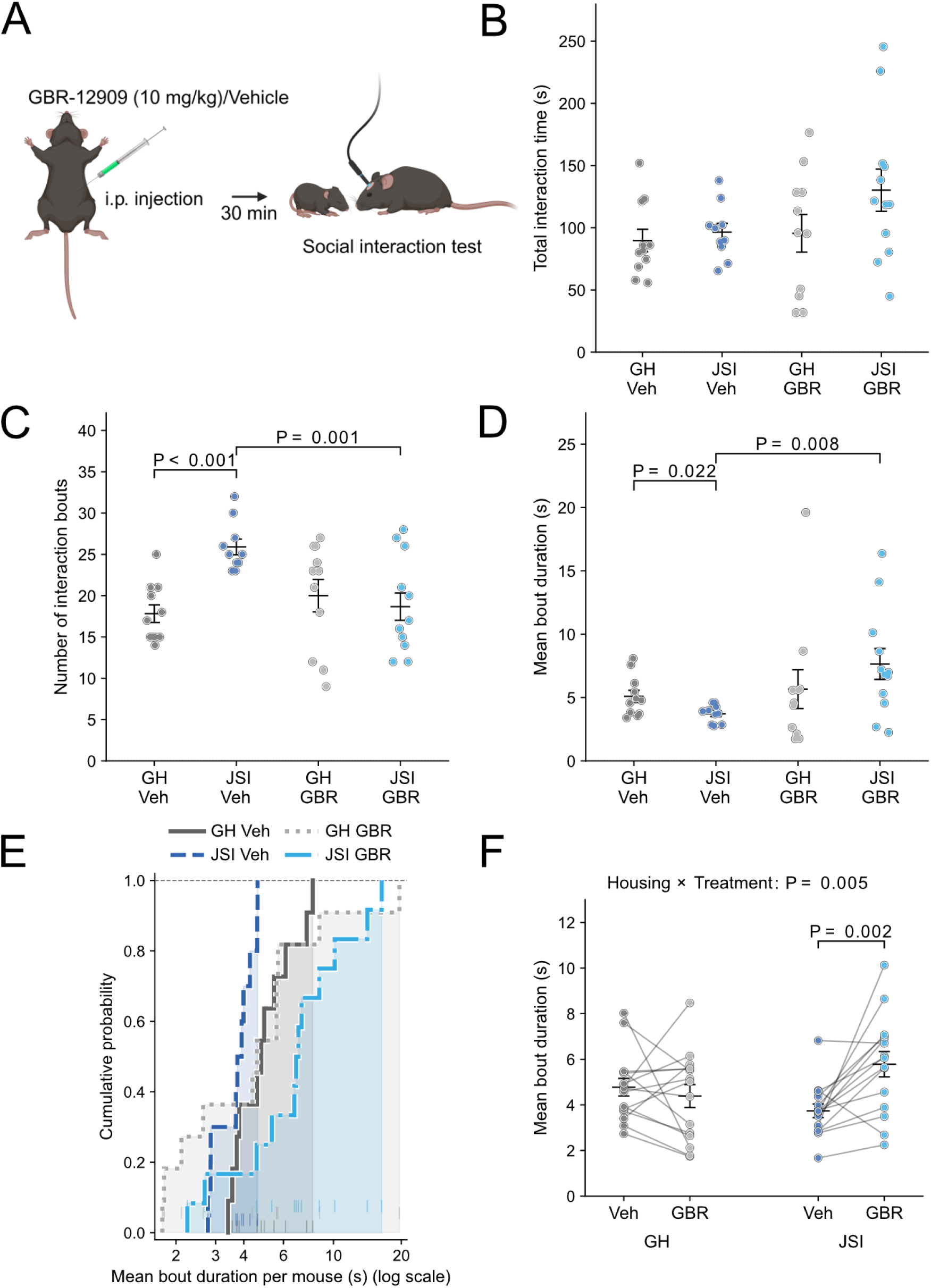
DAT inhibition reorganizes social-bout structure in a housing-dependent manner. ***A***, Injection workflow. GBR-12909 (10 mg/kg, i.p.) or PBS vehicle was administered approximately 30 min before the fixed-sequence object and social interaction assay. ***B***, Mouse-level total social-interaction time during the 5-min social phase in the first-session groups: GH vehicle, n = 11; JSI vehicle, n = 10; GH GBR, n = 11; JSI GBR, n = 12. Housing × Treatment interaction, p = 0.301. ***C***, Mouse-level number of social-interaction bouts in the same first-session groups; Housing × Treatment p = 0.004. GH vehicle versus JSI vehicle, Holm-adjusted p < 0.001; JSI vehicle versus JSI GBR, Holm-adjusted p = 0.003. ***D***, Mouse-level mean social-bout duration in the same first-session groups; Housing × Treatment p = 0.122. GH vehicle versus JSI vehicle: raw p = 0.022; Holm-adjusted p = 0.043; JSI vehicle versus JSI GBR: raw p = 0.008; Holm-adjusted p = 0.017; GH GBR versus JSI GBR: raw and Holm-adjusted p = 0.322. ***E***, Empirical cumulative distributions of mouse-level mean bout duration for the four first-session groups; the x axis is logarithmic. ***F***, Within-mouse mean bout duration in mice with both vehicle and GBR-12909 sessions (cohorts 2 and 3). GH, n = 15 pairs; Holm-adjusted p = 0.512; JSI, n = 15 pairs; Holm-adjusted p = 0.005; two-sided paired t tests with Holm adjustment across the two within-housing comparisons. The Housing × Treatment label gives the two-sided Welch’s t test of within-mouse GBR-minus-vehicle changes between housing groups (p = 0.005). In **B–D** and **F**, points represent mice and bars indicate mean ± SEM. Lines in **F** connect values from the same mouse. Brackets show unadjusted p values from Welch’s t tests (***C, D***) and paired t tests (***F***), all two-sided. Housing × Treatment interactions in B–D were tested using the factorial models described in Methods.

Mean bout duration did not show a significant Housing × Treatment interaction (F(1, 40) = 2.50, p = 0.122; Fig. 5*D*). Group means were 5.10 ± 0.48 s in GH vehicle, 3.73 ± 0.22 s in JSI vehicle, 5.67 ± 1.53 s in GH GBR, and 7.65 ± 1.22 s in JSI GBR mice. Vehicle-treated JSI mice had shorter bouts than vehicle-treated GH mice (raw p = 0.022; Holm-adjusted p = 0.043), and GBR-treated JSI mice had longer bouts than JSI vehicle mice (raw p = 0.008; Holm-adjusted p = 0.017). No treatment-related difference was detected in GH mice (raw and Holm-adjusted p = 0.729), and no housing-related difference was detected under GBR treatment (raw and Holm-adjusted p = 0.322). The distributions of mouse-level mean bout duration illustrated a shift toward longer bouts in GBR-treated JSI mice (Fig. 5*E*).

We also compared mean bout duration in a secondary paired analysis of mice that completed both treatments. GBR-12909 did not significantly change mean bout duration in GH mice (n = 15 pairs; vehicle, 4.77 s; GBR, 4.39 s; raw and Holm-adjusted p = 0.512), but increased it in JSI mice (n = 15 pairs; vehicle, 3.74 s; GBR, 5.78 s; raw p = 0.0024; Holm-adjusted p = 0.0048; Fig. 5*F*). The between-housing difference in within-mouse GBR-minus-vehicle changes was significant (p = 0.0051; two-sided Welch’s t test). Paired total social-interaction time did not change significantly in either housing group (GH raw and Holm-adjusted p = 0.844; JSI raw p = 0.058; Holm-adjusted p = 0.117; n = 15 pairs per group).

In the object phase, Housing × Treatment interactions were not significant for total object-investigation time (F(1, 40) = 0.22, p = 0.645), object-bout count (F(1, 40) = 0.43, p = 0.517), or mean object-bout duration (F(1, 40) = 0.10, p = 0.759; Fig. *S2A–C*). We did not directly test whether the interaction differed between the object and social phases. Mean object-trial velocity did not differ detectably between vehicle and GBR groups within either housing condition (GH, 10.2 ± 1.2 versus 12.9 ± 1.1 cm/s, p = 0.108; JSI, 11.4 ± 2.1 versus 13.2 ± 1.2 cm/s, p = 0.474; unadjusted two-sided Welch’s t tests; Fig. S2*D*).

Together, the first-session and within-mouse analyses indicate that DAT inhibition shifted social interaction in JSI mice toward fewer, longer bouts, restoring bout count to the level of vehicle-treated GH mice (18.7 ± 1.6 versus 17.8 ± 1.1 bouts per 5 min).

### 5.6 DAT inhibition alters the integrated NAc dopamine response in a housing-dependent manner

We then asked whether DAT inhibition altered the dopamine response itself. Social-interaction onset elicited a prominent early NAc dopamine response in all four first-session groups (Fig. 6*A*), and peak amplitude showed no detectable Housing × Treatment interaction (F(1, 40) = 2.01, p = 0.164; Fig. 6*B*). In contrast, signed 0–2 s AUC showed a significant Housing × Treatment interaction (F(1, 40) = 5.86, p = 0.020; Fig. 6*C*), indicating that the effect of GBR-12909 depended on juvenile housing history. Group means (mean ± SEM, z-score·s) were 0.97 ± 0.14 in GH vehicle, 0.40 ± 0.11 in JSI vehicle, 0.61 ± 0.19 in GH GBR, and 0.73 ± 0.10 in JSI GBR mice. Vehicle-treated JSI mice had lower AUC than vehicle-treated GH mice (raw p = 0.004; Holm-adjusted p = 0.008), whereas no housing-related difference was detected under GBR-12909 (raw and Holm-adjusted p = 0.561). The within-housing treatment contrasts were opposite in direction, but neither was significant after Holm correction: mean AUC was higher in JSI GBR than JSI vehicle mice (raw p = 0.035; Holm-adjusted p = 0.070) and lower in GH GBR than GH vehicle mice (raw and Holm-adjusted p = 0.135).

**Figure 6.**
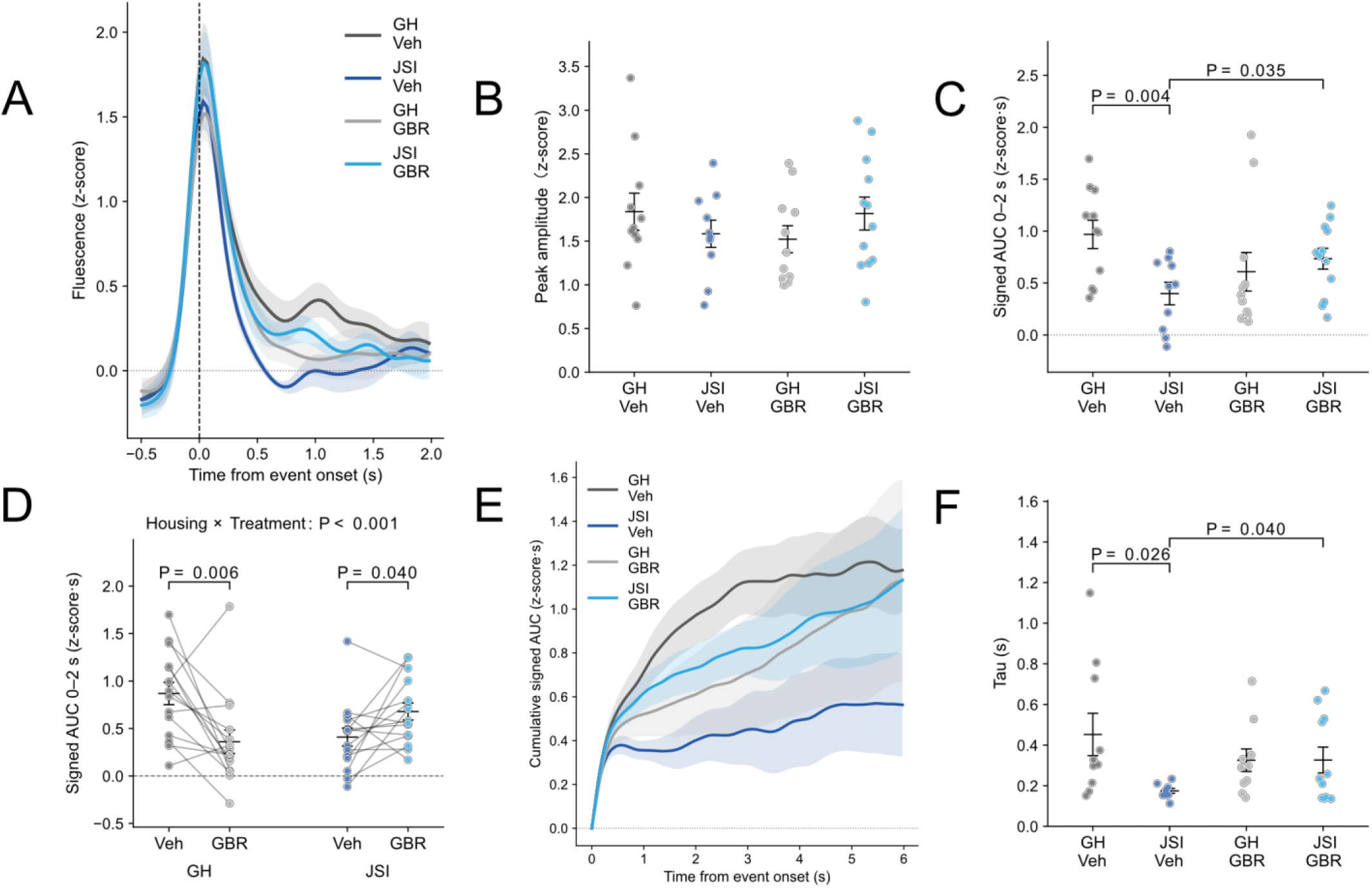
DAT inhibition alters NAc dopamine responses in a housing-dependent manner. ***A***, NAc dopamine responses aligned to social-interaction onset in the primary first-session groups: GH vehicle, n = 11; JSI vehicle, n = 10; GH GBR, n = 11; and JSI GBR, n = 12. Lines show group means and shaded bands show SEM. ***B***, Mouse-level peak amplitude in the same groups as in Figure 6A (Housing × Treatment p = 0.164). ***C***, Mouse-level signed 0–2 s AUC in the same groups; Housing × Treatment p = 0.020. The two bracketed raw comparisons are GH vehicle versus JSI vehicle (p = 0.004) and JSI vehicle versus JSI GBR (p = 0.035). Their Holm-adjusted p values were 0.008 and 0.070, respectively. ***D***, Within-mouse signed 0–2 s AUC in mice with both vehicle and GBR-12909 sessions (cohorts 2 and 3). GH, n = 15 pairs; Holm-adjusted p = 0.013; JSI, n = 15 pairs; Holm-adjusted p = 0.040; two-sided paired t tests with Holm adjustment across the two within-housing comparisons. The Housing × Treatment label gives the two-sided Welch’s t test of within-mouse GBR-minus-vehicle changes between housing groups (p < 0.001). ***E***, Cumulative signed AUC from 0 to 6 s in the same groups as in Figure 6A. Lines show group means and shaded bands show SEM. ***F***, Fitted decay τ in GH vehicle, n = 10; JSI vehicle, n = 9; GH GBR, n = 10; and JSI GBR, n = 11 after fit quality control; Housing × Treatment p = 0.058. The bracketed raw pairwise p values are GH vehicle versus JSI vehicle (p = 0.026) and JSI vehicle versus JSI GBR (p = 0.040). Their Holm-adjusted p values were 0.052 and 0.080, respectively; neither comparison remained significant after correction. In **B–D** and **F**, points represent mice and bars indicate mean ± SEM. Lines in **D** connect values from the same mouse. Brackets show unadjusted p values from Welch’s t tests (***C, F***) and paired t tests (***D***), all two-sided. Housing × Treatment interactions in ***B***, ***C***, and ***F*** were tested using the factorial models described in Methods.

In the secondary paired analysis, GBR-12909 decreased signed 0–2 s AUC in GH mice (n = 15 pairs; mean AUC: vehicle, 0.87 z-score·s; GBR, 0.36 z-score·s; raw p = 0.006; Holm-adjusted p = 0.013) but increased it in JSI mice (n = 15 pairs; raw and Holm-adjusted p = 0.040). The between-housing difference in within-mouse GBR-minus-vehicle changes was significant (p < 0.001; two-sided Welch’s t test; Fig. 6*D*). Cumulative AUC traces over 0–6 s showed the same pattern across the extended window: vehicle-treated JSI mice accumulated less post-onset signal than vehicle-treated GH mice, whereas the two GBR-treated groups accumulated similar amounts (Fig. 6*E*), indicating that the housing-dependent drug effect was not specific to the 0–2 s integration window.

Fitted τ showed a numerical pattern similar to that observed for AUC, although the first-session Housing × Treatment interaction was not significant (F(1, 36) = 3.84, p = 0.058; n = 10, 9, 10, and 11 for GH vehicle, JSI vehicle, GH GBR, and JSI GBR after fit quality control; Fig. 6*F*). Group means (mean ± SEM) were 0.45 ± 0.10 s in GH vehicle, 0.18 ± 0.01 s in JSI vehicle, 0.33 ± 0.06 s in GH GBR, and 0.33 ± 0.06 s in JSI GBR mice. Mean τ was shorter in JSI than in GH mice under vehicle (raw p = 0.026; Holm-adjusted p = 0.052) and longer in JSI GBR than in JSI vehicle mice (raw p = 0.040; Holm-adjusted p = 0.080), although neither contrast was significant after Holm correction. No housing-related difference was detected under GBR-12909 (raw and Holm-adjusted p = 0.992). Directly measured t50 and t20 showed no significant Housing × Treatment interaction (t50, F(1, 40) = 1.39, p = 0.245; t20, F(1, 33) = 1.56, p = 0.220; Fig. S3*A,B*), although both were shortest in vehicle-treated JSI mice. In the secondary paired τ analysis (n = 14 pairs per group), mean τ showed opposite numerical changes in GH and JSI mice, matching the directions observed for AUC. Neither within-housing change was significant after Holm correction (GH, vehicle 0.40 s versus GBR 0.23 s, raw p = 0.030; Holm-adjusted p = 0.060; JSI, vehicle 0.22 s versus GBR 0.31 s, raw p = 0.048; Holm-adjusted p = 0.060), whereas the between-housing difference in paired τ changes was significant (p = 0.0046; two-sided Welch’s t test).

Object-phase dopamine measures did not show a significant Housing × Treatment interaction for signed 0–2 s AUC (F(1, 38) = 0.03, p = 0.858; Fig. S2E), t50 after peak (F(1, 35) = 0.10, p = 0.755), or t20 after peak (F(1, 35) = 0.48, p = 0.494). As in the behavioral analyses, whether the interaction differed between the object and social phases was not tested. In sum, these findings indicate that DAT inhibition alters the integrated NAc dopamine response during social interaction in a housing-dependent manner, with secondary paired analyses showing increases in JSI mice and decreases in GH controls.

### 5.7 Behavioral control assays show no detectable housing-related differences

To determine whether the social-bout phenotype was accompanied by broader nonsocial behavioral changes, we examined open-field behavior and tail-suspension immobility at W16–W17 (Fig. S4). GH and JSI mice did not differ significantly in open-field center time (n = 21 per group; p = 0.448), open-field velocity (n = 21 per group; p = 0.745), or tail-suspension immobility (GH, n = 19; JSI, n = 21; p = 0.972). These assays did not detect accompanying differences in locomotion or in the exploratory and passive-coping measures assessed here; the nonsignificant comparisons do not establish equivalence between housing groups.

## 6. Discussion

JSI altered social-bout organization and accompanying NAc dopamine responses weeks after the mice returned to group housing. Within the analyzed social encounters, JSI mice spent less time interacting, but engaged in more frequent, shorter bouts. Reduced cumulative interaction time therefore captures only part of the behavioral phenotype. This fragmentation co-occurred with a smaller integrated post-onset NAc dopamine response attributable to a faster post-peak decay, without a detectable difference in peak amplitude. Acute DAT inhibition rescued both social-bout fragmentation and interaction-evoked dopamine responses in JSI mice (Fig. 7). These findings indicate that developmental social experience shapes not only the amount of later interaction but also its temporal organization and accompanying dopamine dynamics.

**Figure 7.**
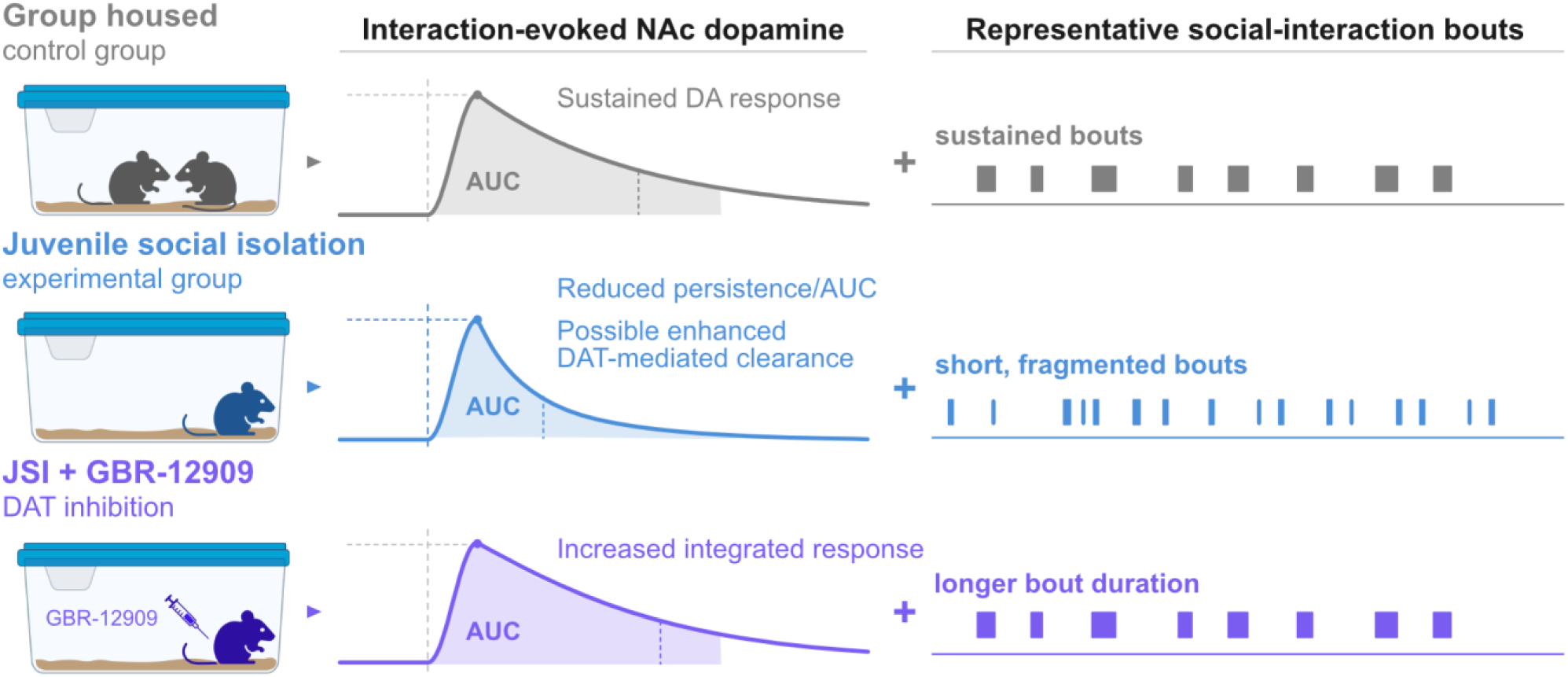
Working model linking JSI, NAc dopamine dynamics, and social-bout structure. Working model relating juvenile housing history to social-bout organization and interaction-evoked NAc dopamine responses. GH mice show longer social bouts and a larger integrated post-onset dopamine response; JSI mice show more frequent, shorter bouts and a smaller integrated response. DAT inhibition shifts JSI behavior toward longer bouts and, in within-mouse comparisons, increases the integrated response in JSI mice while decreasing it in GH mice. The model depicts observed associations.

Postweaning isolation has been reported to increase social interaction in some paradigms (Rivera-Irizarry et al., 2020) but reduce it in others (Bicks et al., 2020; Yamamuro et al., 2020). Our findings show that more frequent contact can coexist with shorter bouts and less total interaction time. A similar pattern has been reported in isolation-reared rats (Minami et al., 2017). In another isolation paradigm, rats spent less time interacting, without detectable differences in the sequence of social behaviors (Van Den Berg et al., 1999), so a reduction in total time does not imply a change in every temporal feature. Because bout frequency and duration can change in opposite directions, measures emphasizing initiation may suggest increased social interaction, whereas measures emphasizing sustained contact may suggest decreased interaction. This explanation remains untested, and isolation duration and subsequent housing also differ across isolation paradigms. Measuring bout frequency and duration alongside total interaction time could reveal whether studies reporting increased or decreased interaction share a pattern of more frequent, shorter encounters.

Initiator-resolved scoring (Bicks et al., 2020) showed that JSI mice initiated more social bouts after regrouping, but these bouts were shorter. This pattern does not support either an increase or a decrease in social motivation. Because bout terminators were not scored, shorter social encounters cannot be attributed specifically to withdrawal by the focal mouse; resolving this would require partner-contingent and sequence-level scoring (Donaldson et al., 2018; Lee et al., 2019). Fragmented engagement may also have functional implications. Social contact regulates subsequent social seeking through homeostatic feedback (Liu et al., 2025). Therefore, the frequent, brief encounters in JSI mice may influence subsequent social seeking differently than the fewer, longer contacts observed in GH mice, although the two groups also differed in total interaction time. A key question is whether encounter frequency and duration affect subsequent social seeking even when total interaction time is the same.

The dopamine difference appeared in the time course of the response rather than in peak amplitude. NAc dopamine accompanies and modulates social interaction (Gunaydin et al., 2014; Dai et al., 2022), and VTA dopamine neurons support social reinforcement learning (Solié et al., 2022). An initiator-resolved analysis also showed a reduced integrated response for focal-initiated bouts. We used fixed post-onset windows for the primary AUC analysis and the descriptive cumulative AUC plots, with the same window applied to all events within each analysis. The smaller integrated response in JSI mice therefore did not result from using a shorter integration interval. AUC may still depend on contact termination, event spacing, encounter order, and time within the session. Social investigation changes over a session (Henriques-Alves and Queiroz, 2015) and NAc dopamine responses change across successive social investigations (Dai et al., 2022). The present data do not establish the direction of causality between dopamine dynamics and bout persistence. A reduced post-onset dopamine response might contribute to shorter engagement; conversely, earlier contact termination might shorten the dopamine response, or a shared circuit alteration could affect both. Selectively prolonging or truncating the post-onset NAc dopamine response would test whether its time course contributes to bout persistence.

Systemic GBR-12909 rescued the fragmented pattern of social interaction in JSI mice, shifting behavior toward fewer, longer bouts. Local NAc infusion of GBR-12909 increased social interaction during reunion after short-term isolation in adult mice (Liu et al., 2025). This makes the NAc a candidate site for the behavioral effect observed here. GBR-12909 also altered NAc dopamine responses: secondary paired analyses showed increased integrated responses in JSI mice and decreased responses in GH controls. Therefore, juvenile housing history may shape later responses to DAT inhibition. However, systemic administration does not establish that the behavioral rescue resulted from drug action in the NAc.

Developmental isolation can alter mesolimbic dopamine function and sensitivity to psychostimulant challenge, although the direction of these effects varies across species, developmental windows, drugs, and assays (Yorgason et al., 2016; Fosnocht et al., 2019; McWain et al., 2022). Increased striatal dopamine uptake after isolation rearing in rats makes altered clearance a plausible contributor to the JSI dopamine phenotype (Yorgason et al., 2016). However, less sustained post-onset release, faster clearance, or both could produce a smaller integrated response and a faster initial decline. Thus, an increase in the integrated response after DAT blockade does not establish excessive baseline uptake. Because DAT function was not measured, direct measurements of dopamine release and uptake in the NAc would help distinguish these possibilities.

Both the behavioral and dopamine response phenotypes persisted at W11–W12, several weeks after regrouping. This is consistent with evidence that postweaning social experience acts during a sensitive developmental period and that the behavioral effects of JSI can persist after subsequent social housing (Makinodan et al., 2012; Bicks et al., 2020; Yamamuro et al., 2020; Park et al., 2021). However, the social environment after isolation can influence recovery. In our study, JSI mice rejoined their original cage mates, including two GH mice that had remained housed together. In a related paradigm, resocialization with socially housed cage mates, but not with other isolated mice, promoted recovery of social interaction (Makinodan et al., 2017). Both phenotypes nevertheless persisted here, although direct comparison is limited by differences in isolation duration, group composition, and outcome measures. Persistence under our regrouping conditions does not establish irreversibility; the observed differences may reflect lasting effects of isolation, altered adaptation to regrouping, or both. DAT inhibition acutely modified social-bout structure and the integrated dopamine response after regrouping, but whether these effects persist beyond the acute treatment period remains unknown. Longitudinal studies varying the timing and social composition of regrouping could determine whether encounter structure and dopamine dynamics recover together or follow distinct trajectories.

Human cohort studies indicate that severe early psychosocial deprivation can be followed by enduring alterations in social engagement even after placement in more supportive environments (Kennedy et al., 2017; Sonuga-Barke et al., 2017). In a separate cohort, signs of attachment disorders were associated with poorer social functioning at age 12 among children with a history of institutional care (Guyon-Harris et al., 2019). fMRI studies have linked early deprivation to blunted striatal responses both to anticipated monetary reward and to positive social cues (Mehta et al., 2010; Hein et al., 2020), although neither study directly measured dopamine. While human behavioral studies assessed social functioning and attachment, we quantified the frequency and duration of individual encounters in mice. Together with our findings, these observations support testing encounter structure as an additional outcome in human studies of recovery after early deprivation.

Several considerations define the scope of these interpretations. Sensor off-kinetics constrain the temporal interpretation of decay measures (Zhuo et al., 2024). The measurements do not establish absolute dopamine concentrations, and recording-specific z-scoring makes event AUC sensitive to recording-wide fluorescence variability. Analyses using alternative normalization would help assess whether this scaling contributes to the opposite-direction drug effects observed in the secondary paired analyses. The crossover was incomplete, and the secondary paired analyses did not account for period, treatment-order, or carryover effects. Only male mice were studied, and the absence of detectable differences in the object, open-field, and tail-suspension measures does not exclude smaller nonsocial effects. Fixed stimulus order and the absence of a significant Housing × Stimulus interaction for dopamine measures further limit claims of social specificity.

Together, these findings show that JSI alters the organization of social encounters and accompanying NAc dopamine dynamics weeks after regrouping. By separating social bout frequency from duration, and dopamine response peaks from post-onset dynamics, we revealed features that cumulative social interaction time and dopamine peak amplitude alone did not capture. Juvenile housing history also shaped the effects of DAT inhibition on bout organization and integrated dopamine responses.

## Acknowledgments

This work was supported by a Whitehall Foundation Research Grant, a grant from the Research Foundation for Opto-Science and Technology, Small Grants from the McDonnell Center for Systems Neuroscience and the McDonnell Center for Cellular and Molecular Neurobiology at Washington University in St. Louis, and start-up funds from the Mallinckrodt Institute of Radiology, Washington University School of Medicine (to M.I.). This work was also supported in part by the National Institute on Aging of the National Institutes of Health (R01AG100231). We thank Yulong Li for making the GRAB-gDA3m dopamine sensor available through Addgene, and all members of the laboratories of M.I. and Sayaka Inoue for support and discussion. Figures 1*A*, 2*A*, 4*A*, and 5*A* were created with BioRender.com. Large language models (Claude, Anthropic; ChatGPT, OpenAI) were used to assist with manuscript editing and consistency review; the authors reviewed all edits and take full responsibility for the content.

## Author contributions

S.F. and M.I. designed research; S.F., D.P., H.L., Y.H., and M.I. performed research; S.F. analyzed data; S.F. and M.I. wrote the paper with input from all authors. M.I. supervised the entire project.

## Supplementary figures

**Figure S1.**
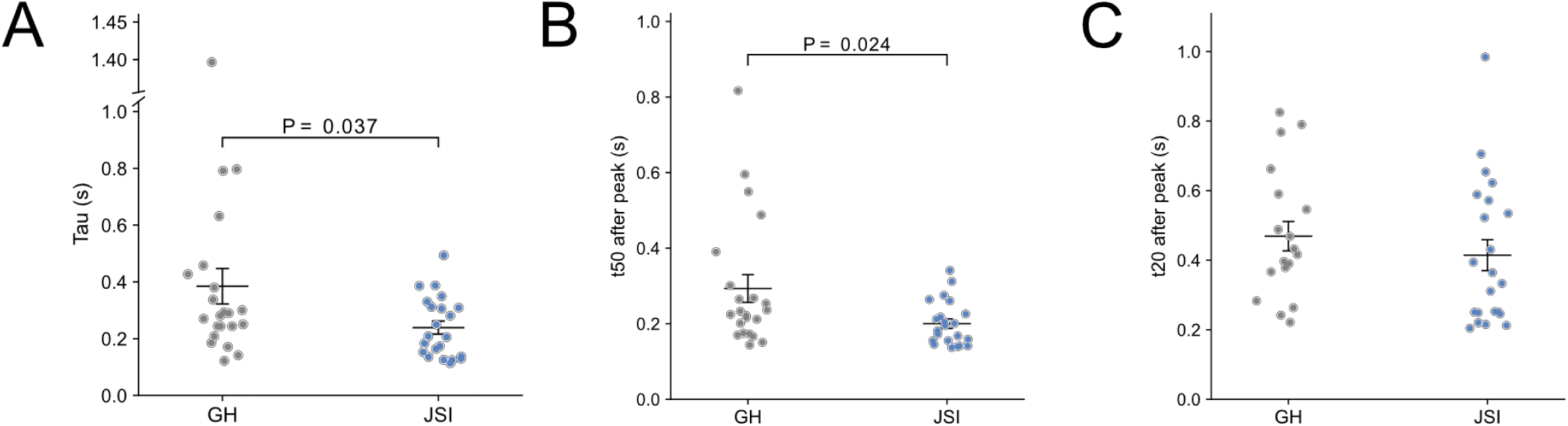
Social-interaction-evoked NAc dopamine decay measures after regrouping. ***A***, Fitted decay time constant, τ (GH, n = 22; JSI, n = 22; p = 0.037). ***B***, t50 after peak (GH, n = 22; JSI, n = 22; p = 0.024). ***C***, t20 after peak (GH, n = 19; JSI, n = 22; p = 0.377). Post-peak decay measures from the primary post-regrouping social-interaction recordings at W11–W12. t50 and t20 are directly measured times from the response peak to the first crossing of 50% and 20% of the peak-to-baseline amplitude, respectively. Mean ± SEM; points represent individual mice. GH–JSI comparisons used two-sided Welch’s t tests; all p values are unadjusted.

**Figure S2.**
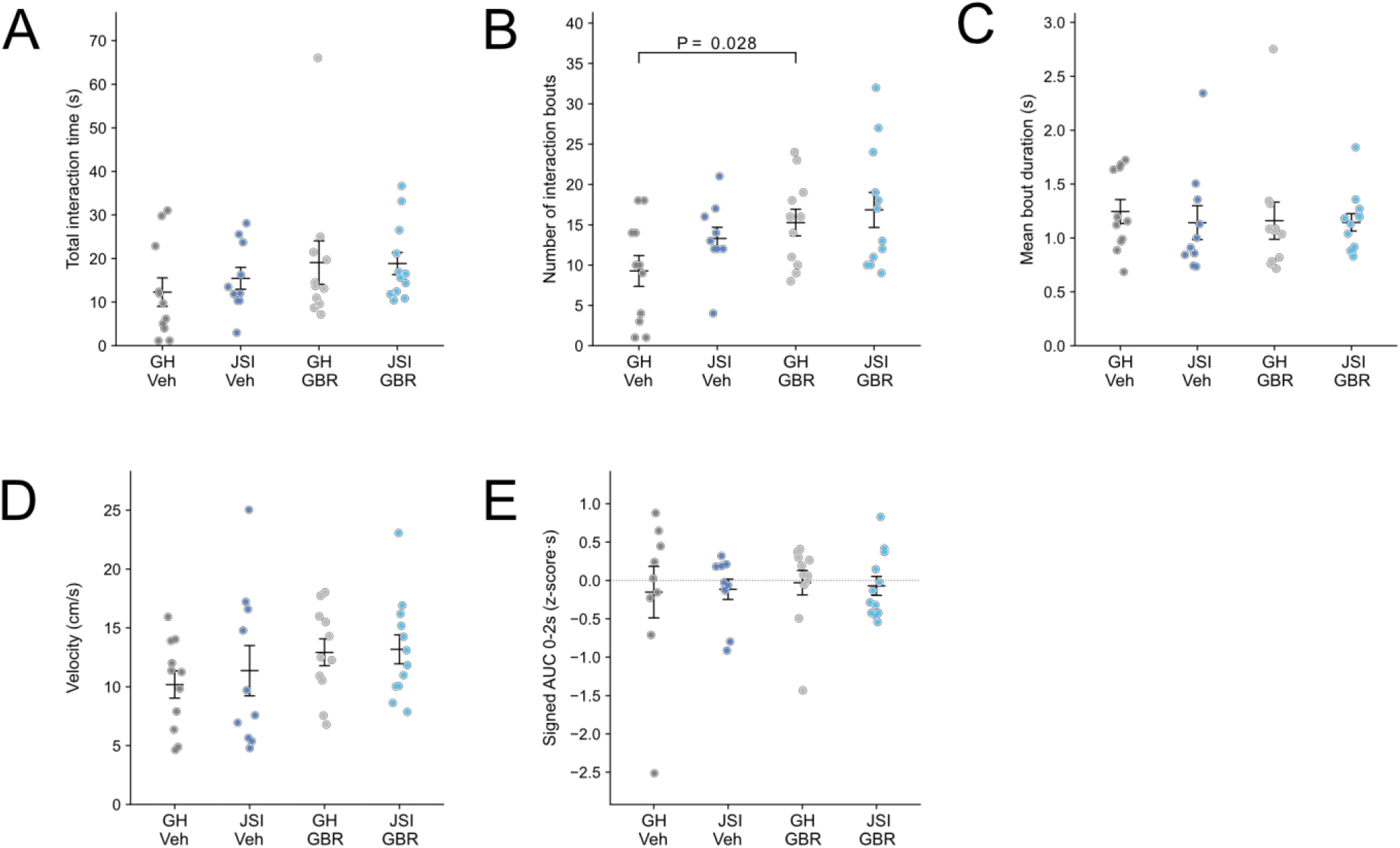
Object-phase outcomes after PBS or GBR-12909. ***A***, Total object-investigation time during the 5-min object phase in the first-session groups (GH vehicle, n = 11; JSI vehicle, n = 10; GH GBR, n = 11; JSI GBR, n = 12). ***B***, Number of object-investigation bouts during the 5-min object phase (n = 11, 10, 11, and 12, respectively). GH vehicle versus GH GBR: raw p = 0.028; Holm-adjusted p = 0.055. This comparison did not remain significant after correction. ***C***, Mean object-bout duration (n = 11, 10, 11, and 12, respectively). ***D***, Mean velocity (cm/s) across the 5-min object-investigation trial (n = 11, 10, 11, and 12, respectively). ***E***, Signed 0–2 s AUC after object-investigation onset (n = 9, 10, 11, and 12, respectively). Two GH vehicle mice had insufficient eligible object events for photometry and were retained for behavioral outcomes. Mean ± SEM; points represent individual mice. Displayed p values are unadjusted.

**Figure S3.**
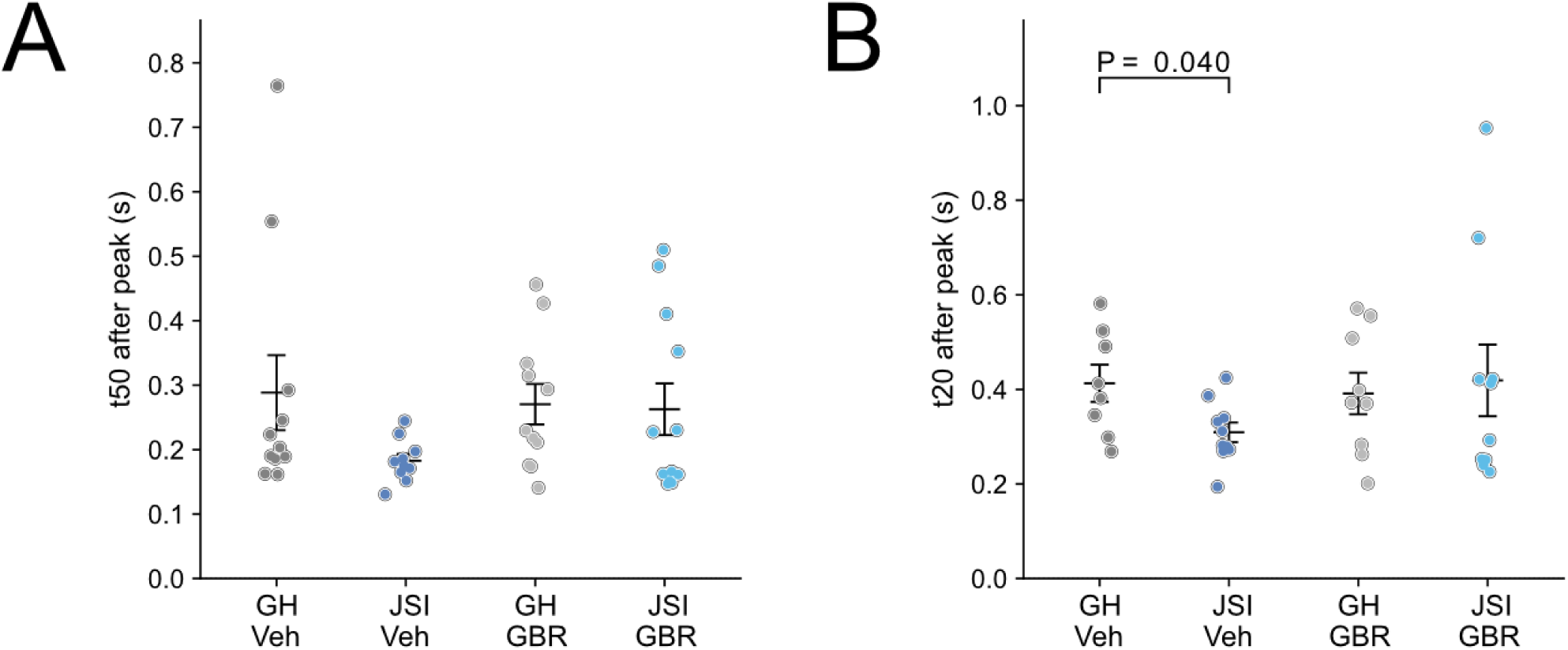
Social-interaction-evoked NAc dopamine decay measures after DAT inhibition. ***A***, First-session t50 after PBS or GBR-12909: GH vehicle, n = 11; JSI vehicle, n = 10; GH GBR, n = 11; JSI GBR, n = 12. No brackets are shown. ***B***, First-session t20 after PBS or GBR-12909: GH vehicle, n = 8; JSI vehicle, n = 10; GH GBR, n = 9; JSI GBR, n = 10. The bracketed unadjusted comparison is GH vehicle versus JSI vehicle (raw p = 0.040; Holm-adjusted p = 0.080). Mean ± SEM; points represent individual mice. Annotations show unadjusted p values; pairwise comparisons used two-sided Welch’s t tests with Holm correction within the two families defined in Methods.

**Figure S4.**
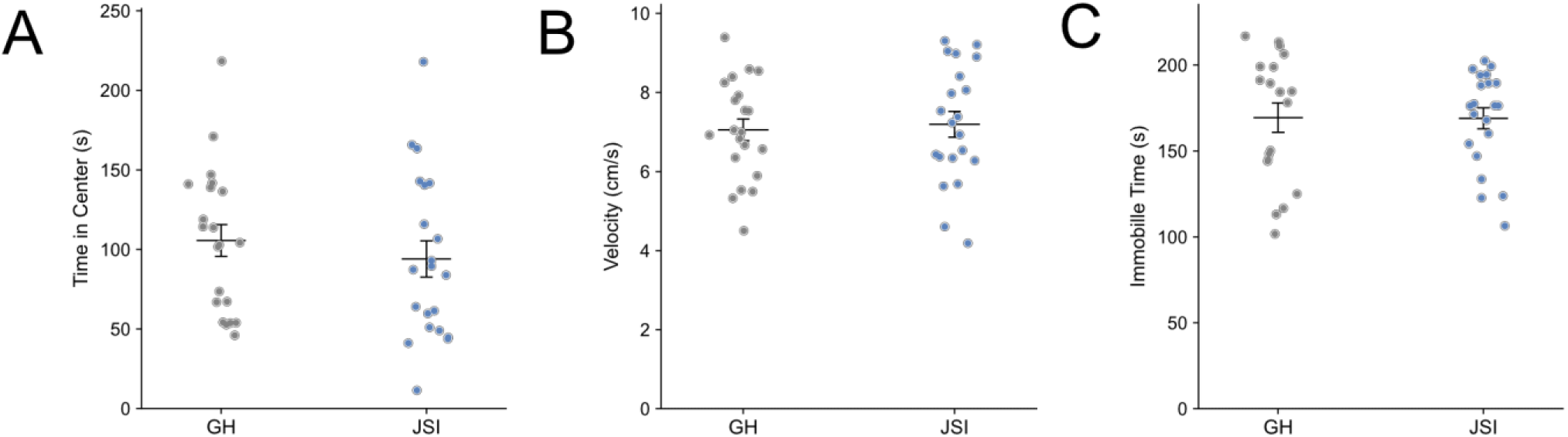
Open-field behavior and tail-suspension immobility after JSI. Behavioral control assays in GH and JSI mice conducted at W16–W17, without drug administration and after completion of pharmacological testing. ***A***, Time spent in the open-field center (GH, n = 21; JSI, n = 21; p = 0.448). ***B***, Mean velocity (cm/s) during the open-field test (GH, n = 21; JSI, n = 21; p = 0.745). ***C***, Immobility time during the tail-suspension test (GH, n = 19; JSI, n = 21; p = 0.972). Mean ± SEM; points represent individual mice. Brackets show unadjusted p values from two-sided Welch’s t tests.

